# Metabolic–Immune Signatures for Progression Risk Stratification in Small Cell Lung Cancer Following Chemoimmunotherapy

**DOI:** 10.64898/2026.12.10.773133

**Authors:** Huanyu Tian, Ruyi Shi

## Abstract

Metabolic heterogeneity in small cell lung cancer (SCLC) may accompany differences in immune recognition. Pathway scoring and consensus clustering of 75 bulk tumor transcriptomes identified two groups (n = 41 and n = 34) with distinct estimated leukocyte fractions. Of 76 pathway contrasts, 74 retained their direction in tumors with lower estimated immune and stromal contributions. The correlation between N-glycan biosynthesis and major histocompatibility complex class I (MHC-I) antigen-processing transcripts was ρ = 0.054 after metabolic-group adjustment and ρ = 0.324 after joint adjustment for group and tissue composition (Benjamini–Hochberg-adjusted P = 0.749 and 0.012, respectively). Nine of 20 selected lipid, energy, and glycan associations had the same direction and met the adjusted significance threshold in both bulk tumors and SCLC cell lines. Single-cell profiles localized antigen-presentation transcripts to tumor and immune populations. The exploratory clinical analysis included 58 patients receiving first-line chemoimmunotherapy across two cohorts, CANTABRICO (n = 26) and IMfirst (n = 32). The integrated model showed limited discrimination of six-month progression-free survival status. The area under the receiver operating characteristic curve was 0.598 (95% bootstrap CI, 0.357 - 0.821) in CANTABRICO and 0.532 (95% bootstrap CI, 0.329 - 0.753) in IMfirst. Both intervals included 0.50, so discrimination was not significantly different from chance in either cohort. These analyses identify candidate links between metabolism and antigen presentation in SCLC.

**Simple Summary.:** Small cell lung cancer often grows and spreads quickly. This study examined whether genes involved in nutrient use and energy production vary alongside genes involved in immune recognition. Gene expression data from 75 tumors separated them into two metabolic groups with different estimated mixtures of immune cells. Most differences between the groups persisted when the analysis focused on tumors estimated to contain fewer immune and supporting cells. Some links between metabolic genes and genes that help immune cells recognize tumors were also observed in cancer cells grown in the laboratory. In two patient groups treated with chemotherapy and immunotherapy, adding gene expression to clinical information did not clearly improve estimates of when the cancer would progress. The findings identify specific links between metabolism and immune recognition that can be tested in future laboratory studies.

## 1. Introduction

Small cell lung cancer (SCLC) is a high-grade neuroendocrine malignancy characterized by rapid growth, early dissemination, and frequent relapse after an initial treatment response [1]. Biallelic inactivation of TP53 and RB1 is nearly universal, yet SCLC tumors exhibit substantial transcriptional heterogeneity [2]. In extensive-stage disease, the phase III IMpower133 and CASPIAN trials demonstrated improved overall survival when the programmed death ligand 1 (PD-L1) inhibitors atezolizumab and durvalumab, respectively, were added to platinum–etoposide [3,4,5]. The variation in outcomes after chemoimmunotherapy motivates investigation of molecular features associated with immune recognition and progression.

Transcriptional classifications of SCLC have centered on lineage-associated gene expression. Rudin et al. proposed groups defined by dominant expression of ASCL1, NEUROD1, POU2F3, or YAP1 [6]. ASCL1 and NEUROD1 are associated with neuroendocrine differentiation, whereas POU2F3 marks a tuft cell-like program. In a subsequent classification, Gay et al. recovered the ASCL1-, NEUROD1-, and POU2F3-associated groups and identified an inflamed group (SCLC-I) with low expression of these three lineage programs and elevated immune and interferon-related gene expression [7]. Single-cell RNA sequencing has further shown that tumors can contain multiple malignant transcriptional states and that immune composition and T-cell states vary across tumors [8,9,10]. In experimental SCLC models, YAP1 expression marks a non-neuroendocrine state [9]. More recently, Zhang et al. used transcriptome-wide clustering to describe proliferative, Notch-inhibited, and immune-infiltrated phenotypes in SCLC [11]. These studies establish transcriptional and immune heterogeneity as features of SCLC and motivate a more focused question about the metabolic programs that accompany this variation.

Experimental studies suggest that metabolic variation in SCLC is partly associated with tumor cell identity. Cargill et al. found increased glycolysis in MYC-overexpressing SCLC models [12]. Solta et al. reported greater mitochondrial content and oxidative phosphorylation in ASCL1-driven models, whereas non-ASCL1 models showed greater dependence on glutaminolysis in their experimental system [13]. The relevance of these observations extends beyond tumor cell energetics. Changes in nutrient availability and the accumulation of metabolites such as lactate can alter the function of immune cells in the tumor microenvironment [14,15,16]. Transcriptomic studies in other cancers have used pathway expression to distinguish metabolic groups and have shown that metabolic programs vary across tumor and immune compartments [17,18]. Together, these observations raise the possibility that metabolic differences among SCLC tumors are accompanied by distinct immune programs. The extent to which this relationship can be detected across human tumors, and how much of it can also be observed in tumor cells, remains an open question.

Antigen processing and presentation link tumor cell state to immune recognition. The major histocompatibility complex class I (MHC-I) pathway processes intracellular proteins and displays the resulting peptides at the cell surface for recognition by CD8⁺ T cells [19]. In SCLC models, loss of neuroendocrine differentiation was accompanied by restored MHC-I expression and antigen presentation [20]. In bulk tumors, however, correlations between metabolic and antigen-presentation signatures may reflect differences in malignant cell state, differences in immune and stromal composition, or both. Cell-line profiles can establish whether a transcriptional association is also detectable outside the tumor microenvironment, while single-cell profiles can identify the populations expressing the relevant genes.

The primary aim of this study was to determine whether metabolic pathway scores identify groups of human SCLC tumors with distinct estimated leukocyte profiles and antigen-presentation programs. Tumor clustering and immune transcriptomic profiling were used to compare these groups. Tissue-composition sensitivity analyses assessed the influence of estimated immune and stromal contributions. SCLC cell-line profiles were used to assess whether selected associations could also be detected in tumor cells, and single-cell RNA sequencing identified which cell populations expressed the relevant genes. An exploratory clinical analysis assessed whether adding pretreatment metabolic and immune signatures to clinical variables improved discrimination of progression-free survival after first-line chemoimmunotherapy [21].

## 2. Materials and Methods

### 2.1. Study Design and Data Sources

Publicly available bulk RNA sequencing, cell-line expression, single-cell RNA sequencing, and previously generated GeoMx expression data were analyzed retrospectively. The GSE60052 discovery dataset contributed 68 SCLC tumors and seven normal lung specimens to the tumor–normal comparison and 75 SCLC tumors to the tumor-only analysis [22,23]. The University of Cologne (UCologne) cohort included 81 SCLC tumors [2,24]. Cancer Cell Line Encyclopedia (CCLE) SCLC cell lines were analyzed separately [25,26]. The single-cell data comprised four primary SCLC specimens from GSE319155 [27]. Clinical analyses used pretreatment GeoMx profiles from IMfirst (GSE261348, 32 patients) and CANTABRICO (GSE261345, 26 patients) [21].

The archived analysis uses R version 4.6.1 on macOS Sequoia 15.6.1 (Apple silicon). Bulk datasets were processed separately. Sample identifiers were matched to the corresponding phenotypic or clinical records, and gene identifiers were harmonized using the annotation for each expression matrix.

### 2.2. Tumor–Normal Differential Expression and Pathway Enrichment

Principal component analysis (PCA) used the 500 most variable genes in the variance-stabilized expression matrix. For the tumor–normal comparison, seven of the 75 tumors were excluded in the original analysis based on proximity to the normal centroid in PCA space. DESeq2 (version 1.52.0) estimated log₂ fold changes for SCLC versus normal lung [28]. Genes with an absolute log₂ fold change of at least 2 and a Benjamini–Hochberg (BH)-adjusted P-value of 0.01 or below [29] were classified as differentially expressed. All genes with finite Wald statistics were ranked by the signed statistic for preranked enrichment of Kyoto Encyclopedia of Genes and Genomes (KEGG) metabolic pathways using fgseaMultilevel from fgsea (version 1.38.0) [30,31,32], with gene set sizes of 10–500. BH adjustment was applied across eligible pathways. Gene Ontology and Reactome over-representation analyses used clusterProfiler (version 4.20.3) and ReactomePA (version 1.56.0), respectively [33,34,35,36]. The gene universe comprises unique Entrez identifiers mapped from genes with finite DESeq2 adjusted P-values using AnnotationDbi (version 1.74.0) and org.Hs.eg.db (version 3.23.1). The Gene Ontology annotation package was GO.db (version 3.23.1). BH adjustment was applied separately by database or Gene Ontology category and direction of differential expression.

### 2.3. Metabolic Pathway Scoring and Tumor Grouping

Human metabolic pathway gene sets were obtained from the Kyoto Encyclopedia of Genes and Genomes (KEGG). The analysis retained pathways with 10–500 genes and representation of at least half of the annotated genes in the expression matrix. Gene set variation analysis (GSVA, package version 2.6.6) was used to estimate relative pathway expression for each tumor [37]. The discovery matrix contained 76 pathway scores. ConsensusClusterPlus (version 1.76.0) [38] used Euclidean k-means with 1,000 resamples, sampling 80% of tumors and retaining all pathway features per iteration (seed 123). Candidate solutions from K = 2 through K = 8 were assessed using the consensus cumulative distribution function, the proportion of pairwise consensus values between 0.1 and 0.9, and silhouette width (cluster, version 2.1.8.3). NbClust (version 3.0.1) index voting [39] provided a complementary assessment. The two groups retained for downstream analysis were designated M1 and M2. Cohen’s d was used to express standardized pathway score differences in the M1-minus-M2 direction.

Each tumor was assigned to the lineage marker with the highest standardized expression among ASCL1, NEUROD1, POU2F3, and YAP1. The group distribution was compared using a 2 × 4 Fisher exact test. Individual marker comparisons used Wilcoxon rank-sum tests with BH adjustment across the four markers. Pathway scores were compared using Welch tests, with BH adjustment across all 76 pathways. Those tests were descriptive because pathway scores were used to define the metabolic groups. Cross-cohort concordance was assessed by comparing the signs of pathway contrasts in discovery and UCologne after selecting the label orientation with the higher combined correlation. A sensitivity analysis allowed either orientation in each of the 10,000 saved permutations. BH adjustment was applied across the two pathway sets separately for the fixed- and either-orientation analyses.

### 2.4. Leukocyte Deconvolution and Metabolic–Immune Associations

Relative leukocyte fractions were estimated with the CIBERSORT R package (version 0.1.0) and the LM22 reference matrix [40]. Rows mapping to the same gene symbol were averaged, and genes with zero expression in all tumors were removed. Non-log-transformed expression was used with quantile normalization disabled and 1,000 permutations. The 22 fractions represent relative proportions within the estimated leukocyte compartment. A sensitivity analysis was restricted to the 36 of 75 tumors with a CIBERSORT fit P-value below 0.05. Group differences were assessed with Wilcoxon rank-sum tests with continuity correction. Cliff’s delta summarized the M1-minus-M2 contrast, and BH adjustment covered all 22 populations separately in the full cohort and the quality-control subset.

Spearman rank correlations were calculated between 76 metabolic pathway scores and 22 LM22 fractions across the 75 tumors. BH adjustment covered all 1,672 pathways–fraction pairs. For subtype-adjusted correlations, the ranked pathway scores and ranked leukocyte fractions were each regressed on metabolic groups, and the residuals were correlated. P-values used a t distribution with n − 3 degrees of freedom and BH adjustment across the 1,672 adjusted tests.

A separate transcript-level analysis compared six metabolic pathways with five immune endpoints: MHC-I display, MHC-I processing, MHC-II, interferon gamma response, and IL10. Multigene scores were the mean of within-cohort standardized log-expression values using the sample standard deviation and requiring all constituent genes. IL10 was tested on the log-expression scale. The Broad/MIT CCLE expression matrix for 50 SCLC cell lines was used on its existing log₂(RPKM + 1) scale, where RPKM is read per kilobase per million mapped reads. Spearman tests and ordinary least squares slope tests with HC3 robust standard errors were BH-adjusted separately across the 30 pairs within each cohort. Sensitivity analyses correlated rank residuals after adjusting for metabolic group, estimated immune and stromal contribution, or a broader composition model that also included estimated M2-like macrophage and CD8 T-cell fractions. The combined model included the broader set of composition covariates and metabolic group. Cross-cohort support required the same correlation direction and BH-adjusted P < 0.05 in both datasets.

### 2.5. Gene Selection and UCologne Comparison

Discovery differential expression was estimated in the 75-tumor log₂-transformed TPM matrix for protein-coding genes using limma (version 3.68.5) [41], with effects reported as M1 minus M2. For differential expression and over-representation analysis, genes were selected at absolute log₂ fold change ≥ 1 and BH-adjusted P < 0.05. Feature screening for classification used moderated t statistics in each training split. Genes belonging to the metabolic pathway sets were excluded from the screen, and up to 1,500 genes were selected in each direction. Screening and model tuning were repeated within nested cross-validation with three repeats of five outer folds and four inner folds [42]. Internal performance was summarized by AUROC and balanced accuracy for LASSO (glmnet, version 5.2), linear support vector machine recursive feature elimination (SVM-RFE, implemented with e1071 version 1.7-17), and random forest models (ranger, version 0.18.0) [43,44,45].

Panel inclusion required support from at least two of LASSO, SVM-RFE, and Boruta (version 10.0.0) [46]. A method supported a gene if it selected the gene in the full-data fit and in at least half of its resampling runs. The resulting panel comprised RHOA, SCARB2, BTG1, SLC38A2, and ARL17A. Expression was displayed as log₂(TPM + 1), where TPM is transcripts per million, for discovery and log₂(FPKM + 1), where FPKM is fragments per kilobase per million mapped reads, for UCologne. Aligned groups in UCologne were compared by Wilcoxon rank-sum tests, with BH adjustment across the five genes in the primary display. Strict mapping required a single symbol row with a unique annotation match. For duplicate symbols, sensitivity analyses retained the row with the highest mean expression or aggregated the matching rows by their sum or mean before log transformation. The primary UCologne display used the highest-mean row for each duplicate symbol. The SCARB2 and ARL17A mappings were designated provisional.

### 2.6. Sensitivity to Estimated Immune and Stromal Contribution

ESTIMATE, implemented with tidyestimate (version 1.1.1), was applied to the discovery tumor expression matrix to calculate ImmuneScore, StromalScore, and the combined ESTIMATEScore [47]. Score distributions were compared between metabolic groups using the Wilcoxon rank-sum test. For the 1,672 pathway–leukocyte pairs, partial Spearman coefficients adjusted for ImmuneScore and StromalScore were compared with the unadjusted coefficients. Associations were retained if the correlation direction was preserved and BH-adjusted P < 0.05 in both analyses.

The 38 tumors with the lowest ESTIMATEScores were rescored and reclustered using k-means (K = 2, 200 random starts), and cluster agreement was summarized by matched labels and the adjusted Rand index. Differences in the original median GSVA scores (M1 minus M2) were compared between the full and restricted cohorts. Ordinary least squares models estimated five-gene expression differences as M2 minus M1 in the full cohort, in the full cohort with ImmuneScore and StromalScore as covariates, and in the restricted subset. BH adjustment was applied across the five genes within each model.

### 2.7. Single-Cell Processing and Cellular Localization

Four GSE319155 SCLC specimens were analyzed (GSM9512690, HGY; GSM9512691, JSJ; GSM9512692, LLF; and GSM9512693, LQG) [27]. Cells with >200 and <5,500 detected genes, >200 and <30,000 unique molecular identifiers, and <20% mitochondrial counts were retained. Seurat (version 6.0.1, with SeuratObject version 5.4.0) [48] was used to normalize expression, select 3,000 highly variable genes, and construct a whole-specimen embedding using 10 principal components and a clustering resolution of 0.5. The immune compartment was reclustered using 20 components and a resolution of 0.8. Marker profiles were reviewed to annotate cell identities. Following screening with scDblFinder (version 1.26.9) [49], 20,202 predicted singlets were retained from 21,864 quality-filtered cells.

For each donor, counts were aggregated within each annotated population and transformed to log₂(counts per million + 1). The mean expression of the five panel genes in tumor-candidate cells defined the ML5 score. HGY and LQG were assigned to the lower-score group and JSJ and LLF to the higher-score group for descriptive comparisons. For antigen-presentation dot plots, donor-by-cell-type summaries required at least 20 cells, and dot size summarized the mean detection percentage across eligible donors. Group summaries retained the donor as the unit of analysis.

One network per donor was inferred from predicted singlets using CellChat (version 2.2.0.9001) and CellChatDB.human [50]. Communication probabilities used the triMean estimator with 100 resamples and no population-size weighting. Cell populations with fewer than 20 cells were filtered, and edges were extracted at nominal within-network P < 0.05. Edge counts were summarized descriptively for selected cell-type pairs and pathways.

### 2.8. Patient-Level Expression Signatures and Clinical Endpoints

The primary clinical analyses used previously published, normalized pretreatment GeoMx expression profiles summarized at the patient level [21]. These profiles were analyzed separately from the single-cell RNA-sequencing data described in Section 2.7. Clinical characteristics, expression profiles, and time-to-event data were linked by patient identifier. A sensitivity analysis averaged region-level expression within each patient. Time-to-event analyses used the source follow-up and censoring fields, expressed in months. Six-month progression-free survival (PFS) status was defined as an event by six months or documented event-free follow-up through six months. Patients censored before six months had unknown six-month status. Complete or partial response under the Response Evaluation Criteria in Solid Tumors (RECIST) [51] was classified as response, and stable or progressive disease was classified as nonresponse.

Clinical signatures were restricted to usable genes represented on the published GeoMx panel. The immune/antigen-presentation composite combined standardized MHC-I display, MHC-I processing, and interferon gamma response scores. Oxidative phosphorylation was summarized by a 27-gene score (OXPHOS27). Concordance between panel-restricted signatures and the corresponding full signatures or archived GSVA scores was evaluated with Spearman correlations within the bulk cohorts when sufficient gene coverage was available.

### 2.9. Reciprocal Clinical Model Evaluation and Statistical Reporting

The clinical baseline used age and Eastern Cooperative Oncology Group (ECOG) performance status. The integrated model added the immune and antigen-presentation composite and OXPHOS27. Single-feature comparators added the composite, OXPHOS27, interferon gamma response, the combined MHC-I score, or CD274 expression to the clinical baseline. Ridge-penalized Cox models were fitted for PFS with the base R optim function [52]. Each cohort served once as the training set and once as the evaluation set. Four-fold cross-validation within the training cohort selected the ridge penalty. Gene, signature, and predictor scaling were estimated from the applicable training partition at every stage.

The training cohort’s median linear predictor defined the risk threshold for the evaluation cohort. Kaplan–Meier curves [53] computed with survival (version 3.8-13) summarized PFS by risk group and were compared with nominal log-rank tests. Discrimination was measured using the PFS concordance index, binary AUROC for six-month PFS among patients with known status, and AUROC for RECIST nonresponse using the PFS-trained score. Percentile confidence intervals were conditional on the fitted models and were obtained from 1,000 paired patient bootstrap replicates within the evaluation cohort. The bootstrap did not repeat model development or penalty selection. IMfirst and CANTABRICO were both used to assess shared GeoMx assay coverage, gene-expression variability, and the number of patients with evaluable endpoints. Assay coverage and expression variability informed which genes could be retained in the panel-restricted signatures. Endpoint counts were used to assess feasibility, and gene selection did not use associations with clinical outcomes. The gene lists were fixed before reciprocal model fitting. In each direction, model fitting, ridge-penalty selection, predictor scaling, and risk-threshold estimation used only the training cohort. Because both cohorts had contributed to preparing the signatures, the reciprocal evaluation was exploratory. Independent validation would require a separate cohort.

## 3. Results

### 3.1. SCLC and normal lung differ in bulk transcriptional profiles

The first principal component explained 27.2% of the variance and separated most of the 68 SCLC tumors from the seven normal lung specimens. The second component explained 11.7% (Figure 1a). Differential expression included higher expression of surfactant-associated genes such as SFTPC and SFTPA2 in normal lung and higher expression of FAM83A in SCLC (Figure 1b). Ranked enrichment identified positive enrichment of pyrimidine metabolism and alanine, aspartate, and glutamate metabolism in SCLC, whereas glycosaminoglycan degradation and cytochrome P450 drug metabolism were enriched toward normal lung (Figure 1c). Over-representation analysis identified extracellular matrix organization among genes expressed more highly in normal lung and terms related to chromatin and the initiation of DNA replication among genes expressed more highly in SCLC (Figure 1d).

**Figure 1.**
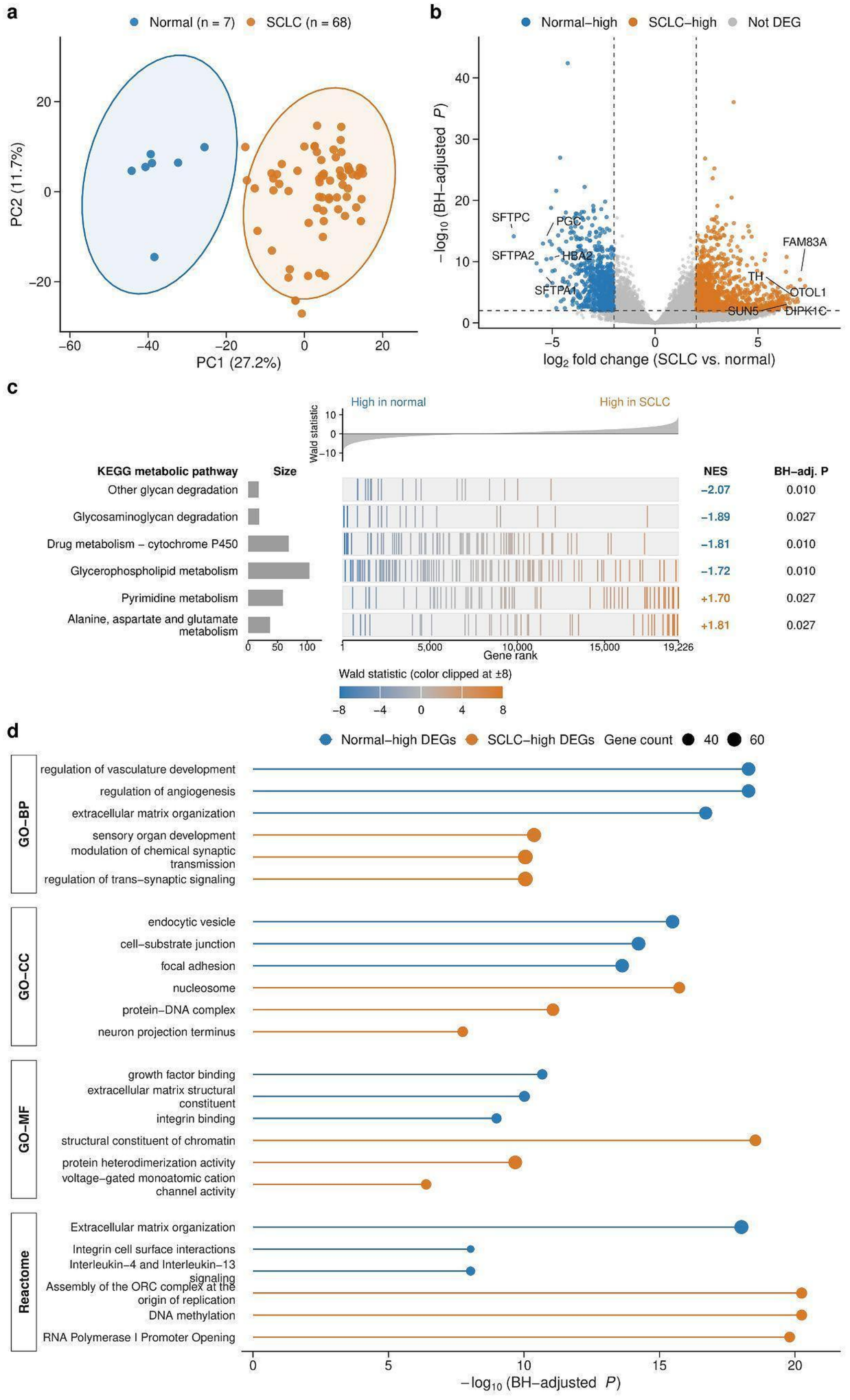
Bulk transcriptional differences between SCLC and normal lung. (a) Principal component analysis (PCA) of 68 SCLC and seven normal-lung samples. PC1 and PC2 account for 27.2% and 11.7% of variance, respectively. Ellipses represent 95% normal-theory data ellipses. (b) Volcano plot of log₂ fold changes for SCLC versus normal lung and −log₁₀ Benjamini–Hochberg (BH)-adjusted P-values. (c) Kyoto Encyclopedia of Genes and Genomes (KEGG) metabolic pathways from gene set enrichment analysis (GSEA) of Wald-ranked genes. Tick marks locate pathway genes in the ranked list. Negative normalized enrichment scores (NES) indicate enrichment toward normal lung and positive scores toward SCLC. (d) Over-representation of Gene Ontology biological process (GO-BP), cellular component (GO-CC), molecular function (GO-MF) and Reactome terms among differentially expressed genes (DEGs), analyzed by direction of expression. Dot size denotes gene count and horizontal position shows −log₁₀(BH-adjusted P).

### 3.2. Metabolic scores identify two groups among SCLC tumors

Metabolic pathway scores separated the 75 discovery tumors into M1 (n = 41) and M2 (n = 34) (Figure 2a). M1 had higher scores for steroid hormone biosynthesis, retinol metabolism, and xenobiotic metabolism by cytochrome P450. M2 had higher scores for inositol phosphate metabolism, lysine degradation, and several glycan biosynthesis pathways (Figure 2d,e). All four marker-dominance groups were represented across the two metabolic groups, and the overall distribution did not meet the BH-adjusted significance threshold (P = 0.0560, Figure 2b). Individual ASCL1 and YAP1 expression was higher in M2, whereas NEUROD1 and POU2F3 expression did not differ at the BH-adjusted threshold (Figure 2c).

**Figure 2.**
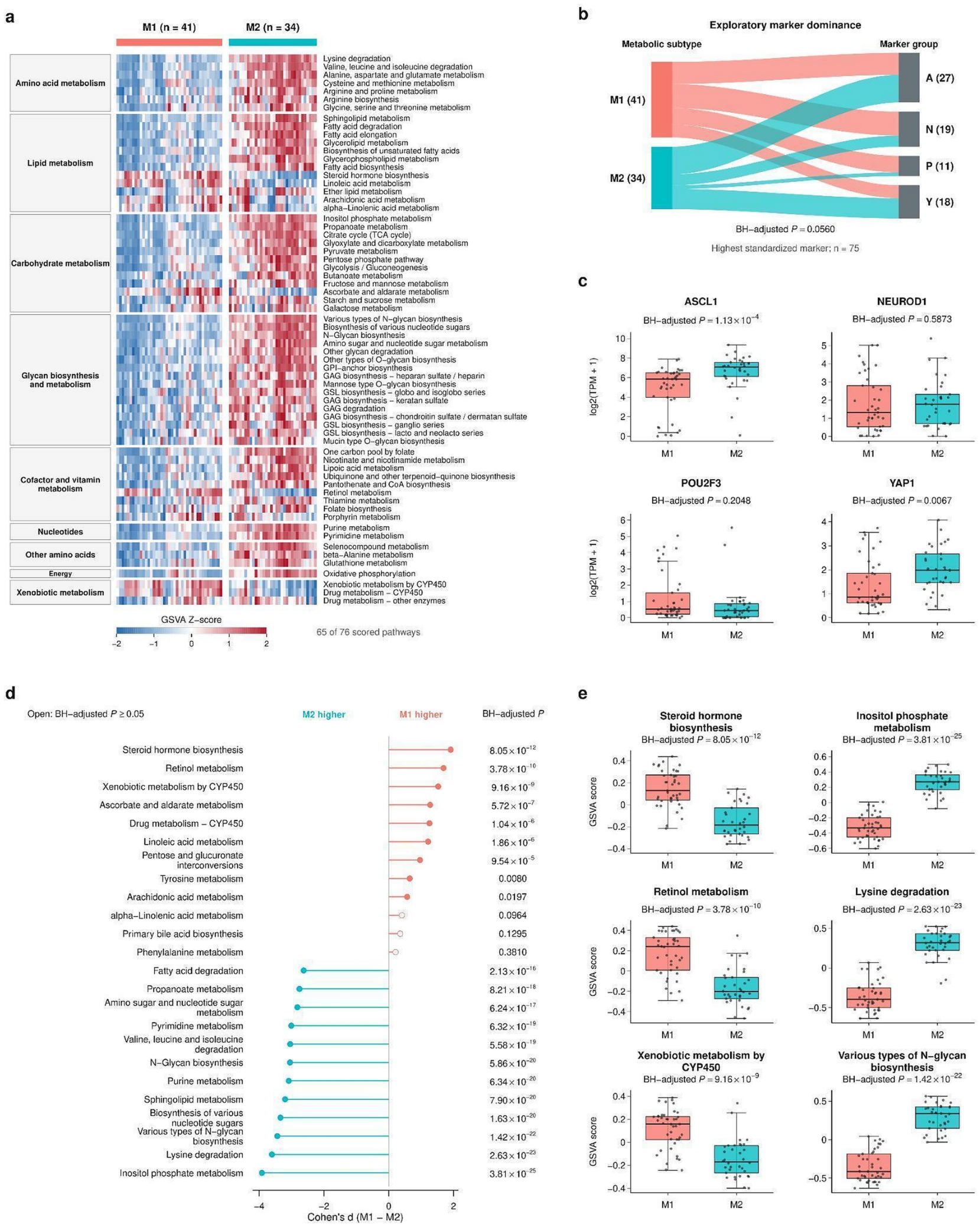
Metabolic pathway profiles of the M1 and M2 SCLC groups. (a) Heatmap of standardized gene set variation analysis (GSVA) scores for 65 of 76 scored pathways in 75 tumors. (b) Distribution of M1 and M2 tumors across exploratory A, N, P and Y marker-dominance groups, assigned by the highest standardized expression among ASCL1, NEUROD1, POU2F3 and YAP1. (c) ASCL1, NEUROD1, POU2F3 and YAP1 expression by metabolic group, shown as log₂(transcripts per million [TPM] + 1). (d) Selected pathway differences expressed as Cohen’s d for M1 minus M2. Open symbols indicate BH-adjusted P ≥ 0.05. (e) GSVA score distributions for three selected pathways higher in M1 and three higher in M2.

### 3.3. Metabolic groups differ in estimated leukocyte composition

The estimated LM22 fractions varied within both metabolic groups (Figure 3a). Resting memory CD4 T-cell and M2 macrophage fractions were higher in M2, while activated dendritic-cell fractions were also higher in M2. Activated natural killer-cell, resting dendritic-cell, and regulatory T-cell fractions were higher in M1 (Figure 3b). Several lipid, glycan, and energy pathway scores were positively correlated with immune fractions higher in M2, including the resting memory CD4 T-cell fraction (Figure 3c). In the 36-tumor deconvolution quality-control subset, none of the six displayed differences met BH-adjusted P < 0.05 (Figure 3d). Five associations met the threshold after adjustment for metabolic group, including negative correlations of the monocyte fraction with N-glycan biosynthesis and oxidative phosphorylation and a positive correlation of the neutrophil fraction with porphyrin metabolism (Figure 3e).

**Figure 3.**
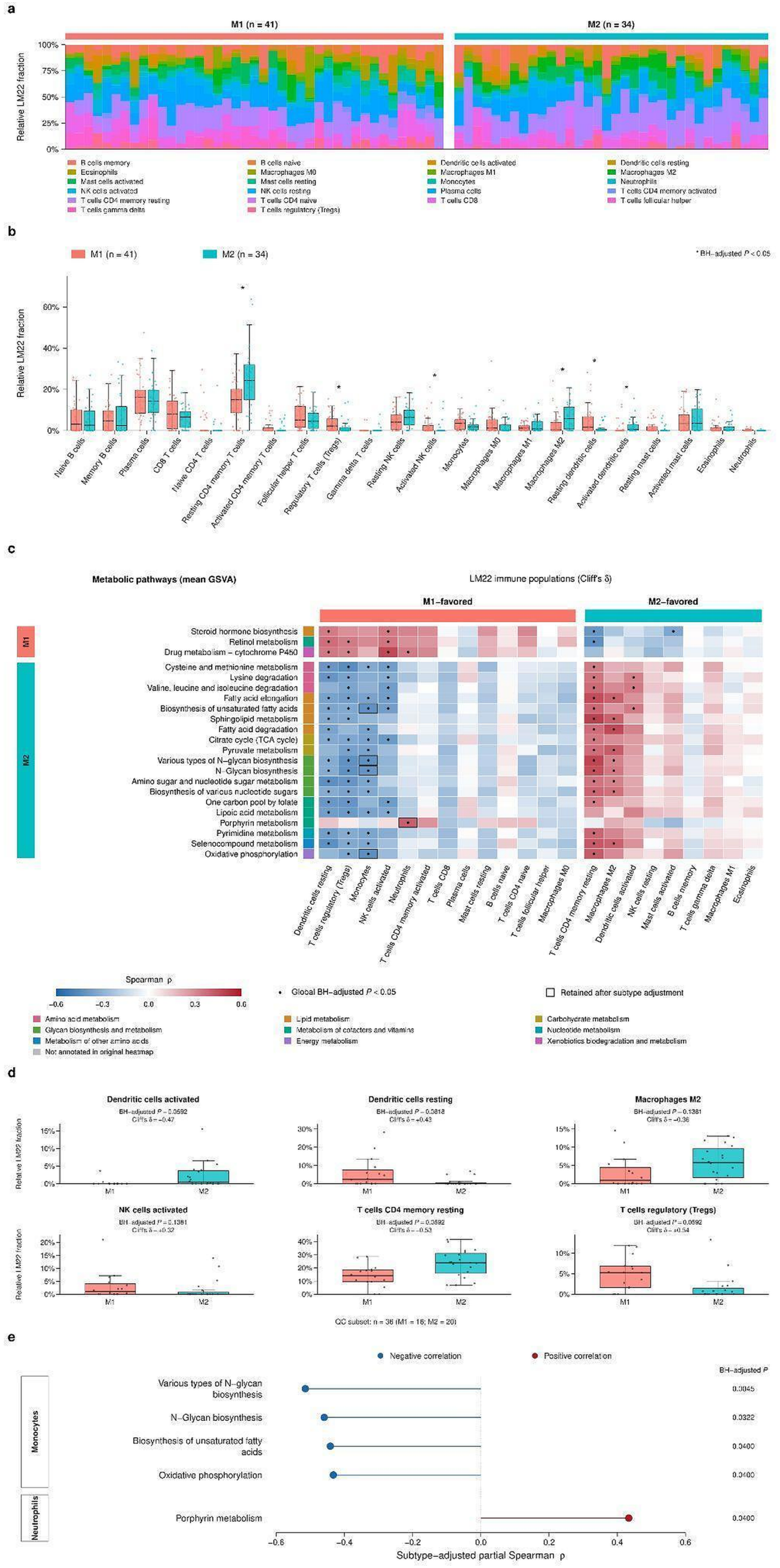
Estimated leukocyte composition and its association with metabolic pathway scores. (a) Relative fractions of 22 LM22 leukocyte populations across M1 and M2 tumors. (b) Fraction distributions by metabolic group. Asterisks denote BH-adjusted P < 0.05. (c) Spearman correlations between selected GSVA scores and LM22 fractions. Dots denote BH-adjusted P < 0.05 in the global analysis and outlines identify associations retained after metabolic-group adjustment. (d) Six selected cell fractions in the deconvolution quality-control subset (CIBERSORT fit P < 0.05, 36 tumors, M1 = 16 and M2 = 20). Cliff’s delta summarizes the group contrast. (e) Five associations retained after adjustment for metabolic group, plotted as partial Spearman coefficients.

### 3.4. Metabolic associations with antigen-presentation transcripts depend on adjustment

In the discovery cohort, the association between N-glycan biosynthesis and MHC-I processing was near zero after adjustment for metabolic group alone (partial Spearman ρ = 0.054, BH-adjusted P = 0.749). The association was positive after joint adjustment for metabolic group and estimated tissue composition (partial Spearman ρ = 0.324, BH-adjusted P = 0.012). The marked attenuation of the unadjusted correlation (Spearman ρ = 0.51, BH-adjusted P = 2.7 × 10⁻⁵) after adjustment for metabolic group alone suggests that the pooled association largely reflected differences between metabolic groups. In unadjusted analyses, N-glycan biosynthesis also correlated with MHC-I display (ρ = 0.49, BH-adjusted P = 4.8 × 10⁻⁵), and fatty acid elongation, unsaturated fatty acid biosynthesis, and the citrate cycle correlated positively with MHC-I processing (ρ = 0.52–0.53, Figure 4b). Cytochrome P450 drug metabolism and retinol metabolism correlated positively with IL10 expression in the discovery cohort (Figure 4a). In the cell-line comparison, 9 of 20 lipid, energy, and glycan associations had the same direction and attained BH-adjusted P < 0.05 in both datasets. None of the 10 drug- and retinol-related comparisons met both criteria (Figure 4c).

**Figure 4.**
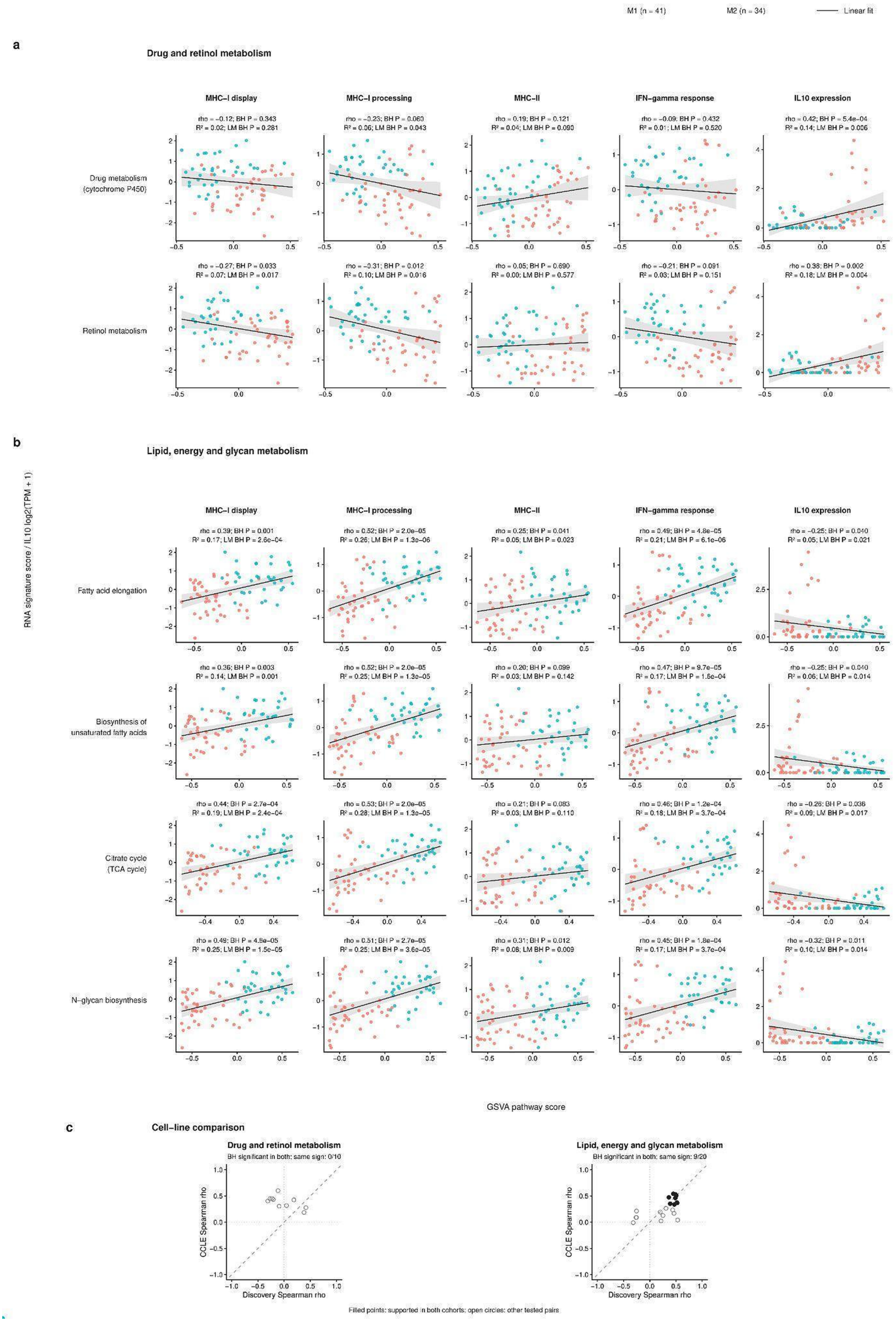
Associations between metabolic pathway scores and antigen-presentation or immune-response transcripts. (a) Cytochrome P450 drug metabolism and retinol metabolism scores plotted against signatures for major histocompatibility complex (MHC) class I display and processing, MHC class II and interferon gamma response, and against IL10 expression. (b) Corresponding comparisons for fatty acid elongation, unsaturated fatty acid biosynthesis, the citrate cycle and N-glycan biosynthesis. Color denotes metabolic group. Lines are ordinary least squares fits. Annotations report unadjusted Spearman ρ and linear-model R², with BH-adjusted P-values for the correlation and slope tests. (c) Spearman coefficients in discovery tumors versus Cancer Cell Line Encyclopedia (CCLE) SCLC cell lines. Filled points indicate associations with the same direction and BH-adjusted P < 0.05 in both datasets.

### 3.5. A five-gene panel summarizes the discovery metabolic-group contrast

At an absolute log₂ fold change of at least 1 and BH-adjusted P < 0.05, 5,485 genes were expressed more highly in M2 and 13 in M1 (Figure 5a). Among genes higher in M2, over-represented terms included RNA splicing, ribosomal functions, and cell-cycle regulation (Figure 5b). The stability analysis retained RHOA, SCARB2, BTG1, SLC38A2, and ARL17A, all more highly expressed in M2 in discovery (Figure 5c,e). Across the four model variants, mean fold AUROC ranged from 0.982 to 0.990 and balanced accuracy from 0.888 to 0.932 in repeated nested cross-validation against the fixed discovery group labels (Figure 5d). In UCologne, RHOA was higher in M2-like tumors (BH-adjusted P = 0.0058). SCARB2 had a concordant difference with a BH-adjusted P of 0.0163 under a provisional duplicate-symbol mapping. BTG1, SLC38A2, and ARL17A did not meet the adjusted significance threshold (Figure 5e).

**Figure 5.**
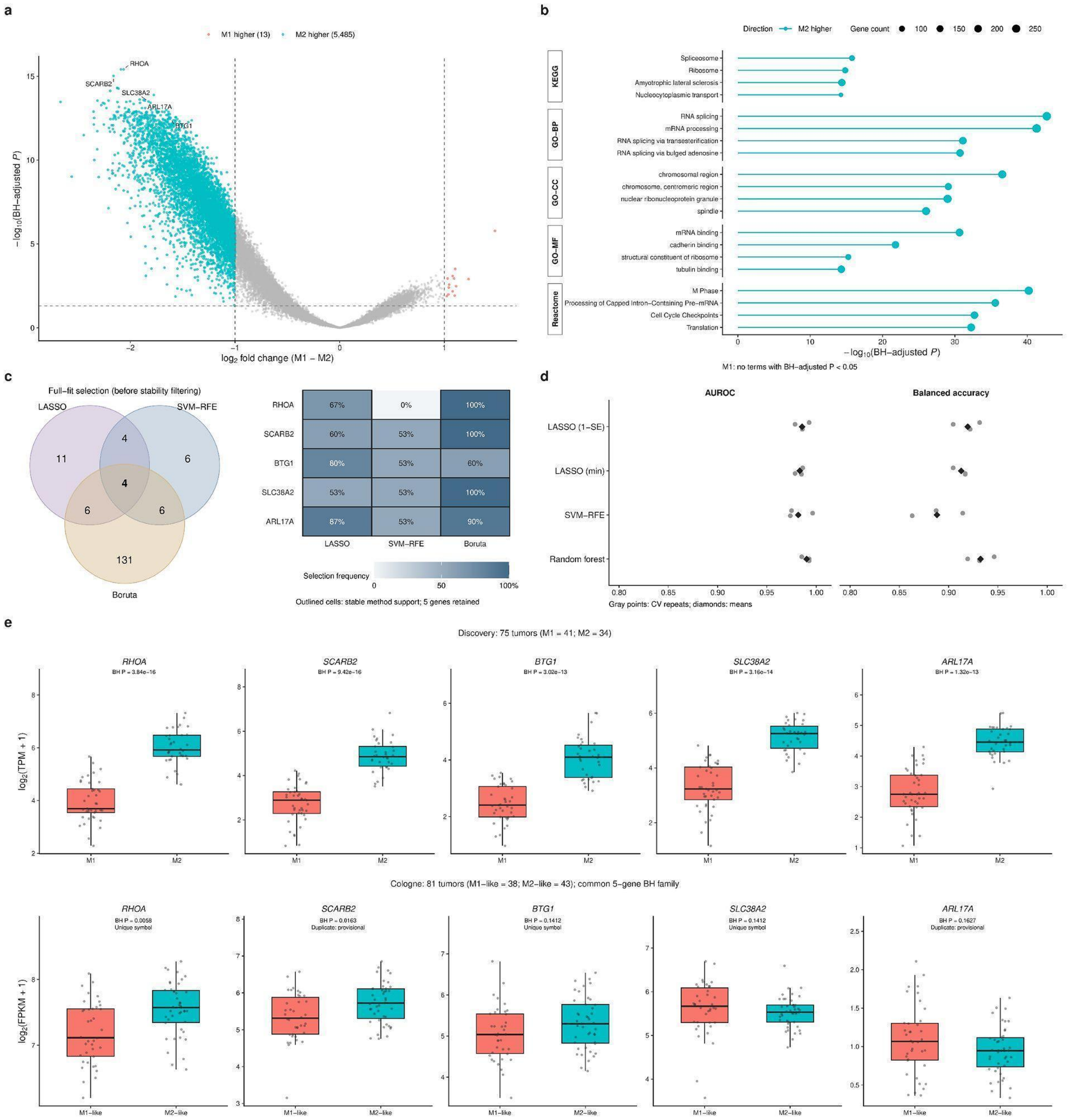
Transcriptome-wide group differences and selection of a five-gene panel. (a) Volcano plot of the M1-minus-M2 log₂ fold change and −log₁₀(BH-adjusted P). (b) Selected KEGG, GO and Reactome terms over-represented among genes expressed more highly in M2. Dot size denotes gene count. (c) Overlap of full-fit selections before stability filtering and selection frequencies for the five retained genes using least absolute shrinkage and selection operator (LASSO), support vector machine recursive feature elimination (SVM-RFE) and Boruta. (d) Nested cross-validation estimates of area under the receiver operating characteristic curve (AUROC) and balanced accuracy. Gray dots denote repeats and diamonds denote means. (e) Five-gene expression distributions in discovery (75 tumors) and Cologne (81 tumors, 38 M1-like and 43 M2-like), shown on each cohort’s indicated scale. Cologne P-values use a five-gene BH family. The displayed SCARB2 and ARL17A comparisons use the highest-mean row under provisional duplicate-symbol mappings.

### 3.6. Metabolic contrasts persist after sensitivity analyses for tissue composition

ImmuneScore, StromalScore, and ESTIMATEScore did not differ between M1 and M2 at BH-adjusted P < 0.05 (Figure 6a). Of the 1,672 pathway–leukocyte correlations, 40 met the retention criteria after composition adjustment (Figure 6b). After reclustering the 38 tumors with the lowest ESTIMATEScores, 36 retained their original assignments (adjusted Rand index = 0.795, Figure 6c). The direction of the M1–M2 score contrast was unchanged for 74 of 76 pathways, with 65 retaining the same direction and meeting the adjusted significance threshold in both analyses (Figure 6d). The five candidate genes remained more highly expressed in M2 in the full-cohort, composition-adjusted, and lower-ESTIMATE models (Figure 6e).

**Figure 6.**
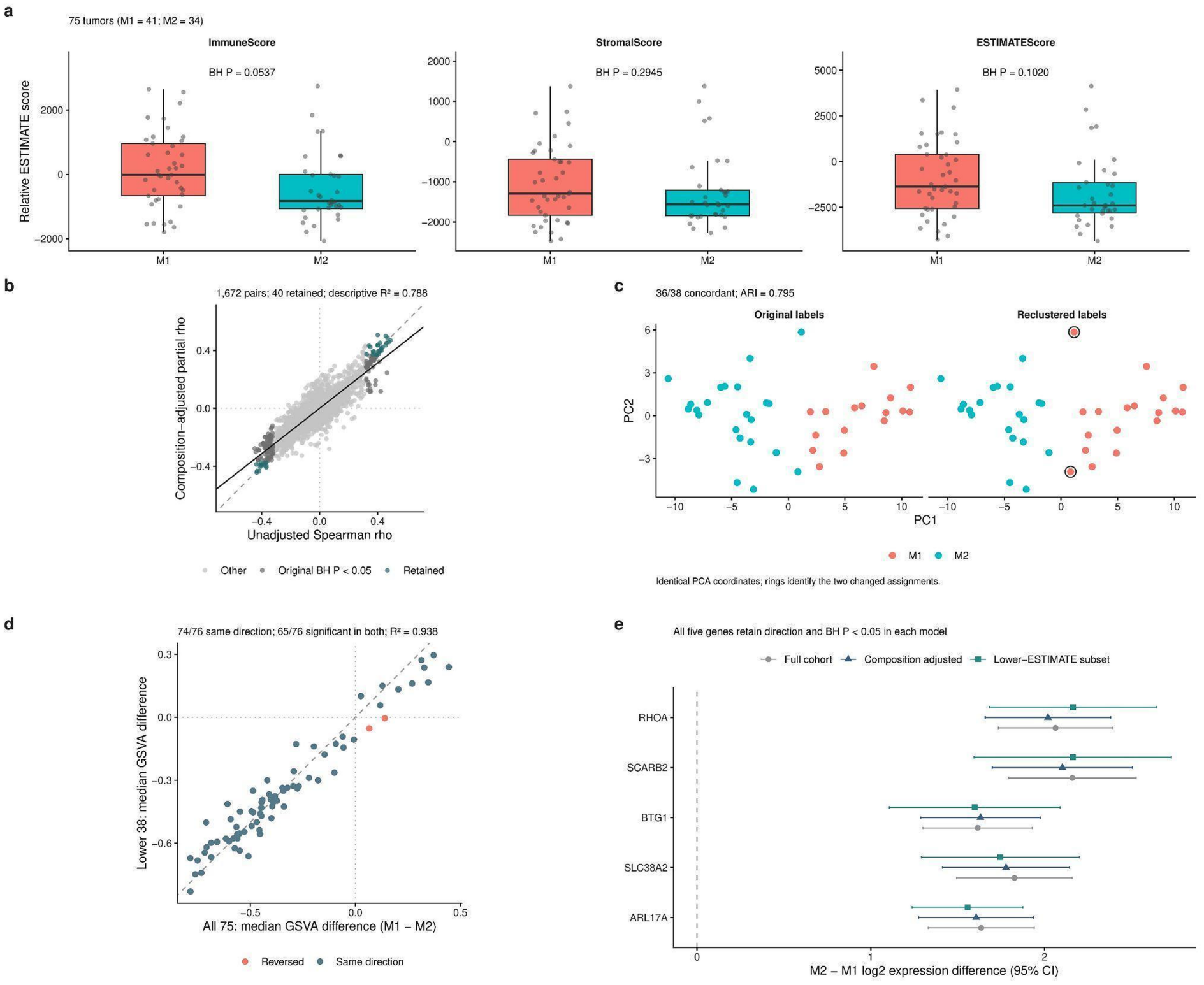
Sensitivity of metabolic grouping and associated signals to estimated tissue composition. (a) ImmuneScore, StromalScore and ESTIMATEScore for the 75 discovery tumors. (b) Unadjusted Spearman and composition-adjusted partial Spearman coefficients for 1,672 pathway–immune pairs, highlighting 40 retained associations. (c) Original and reclustered labels in the 38 tumors with lower ESTIMATEScores, displayed at identical PCA coordinates. Rings mark the two changed assignments. ARI denotes adjusted Rand index. (d) Full-cohort versus lower-ESTIMATE median GSVA score differences for 76 pathways, expressed as M1 minus M2. (e) M2 minus M1 log₂ expression differences and 95% confidence intervals (CIs) for the five candidate genes in the full cohort, model adjusted for ImmuneScore and StromalScore, and lower-ESTIMATE subset.

### 3.7. Single-cell profiles localize antigen-presentation and macrophage programs

Single-cell analysis of four donors localized MHC-I display and processing transcripts to tumor-candidate and immune populations. MHC-II transcripts were more prominent in several immune populations, including macrophages, dendritic candidates, and B cells (Figure 7a,b,e). The two ML5-high donors had a higher mean fraction of CD8 T cells among resolved immune cells than the two ML5-low donors (Figure 7c,d). MHC-I display scores in tumor-candidate cells were lower in the two ML5-high donors. Macrophage profiles in the same group showed higher fatty acid elongation scores (Figure 7f,g). These comparisons describe the four donors. The inferred ligand–receptor profiles varied by donor and cell pair (Figure 7h).

**Figure 7.**
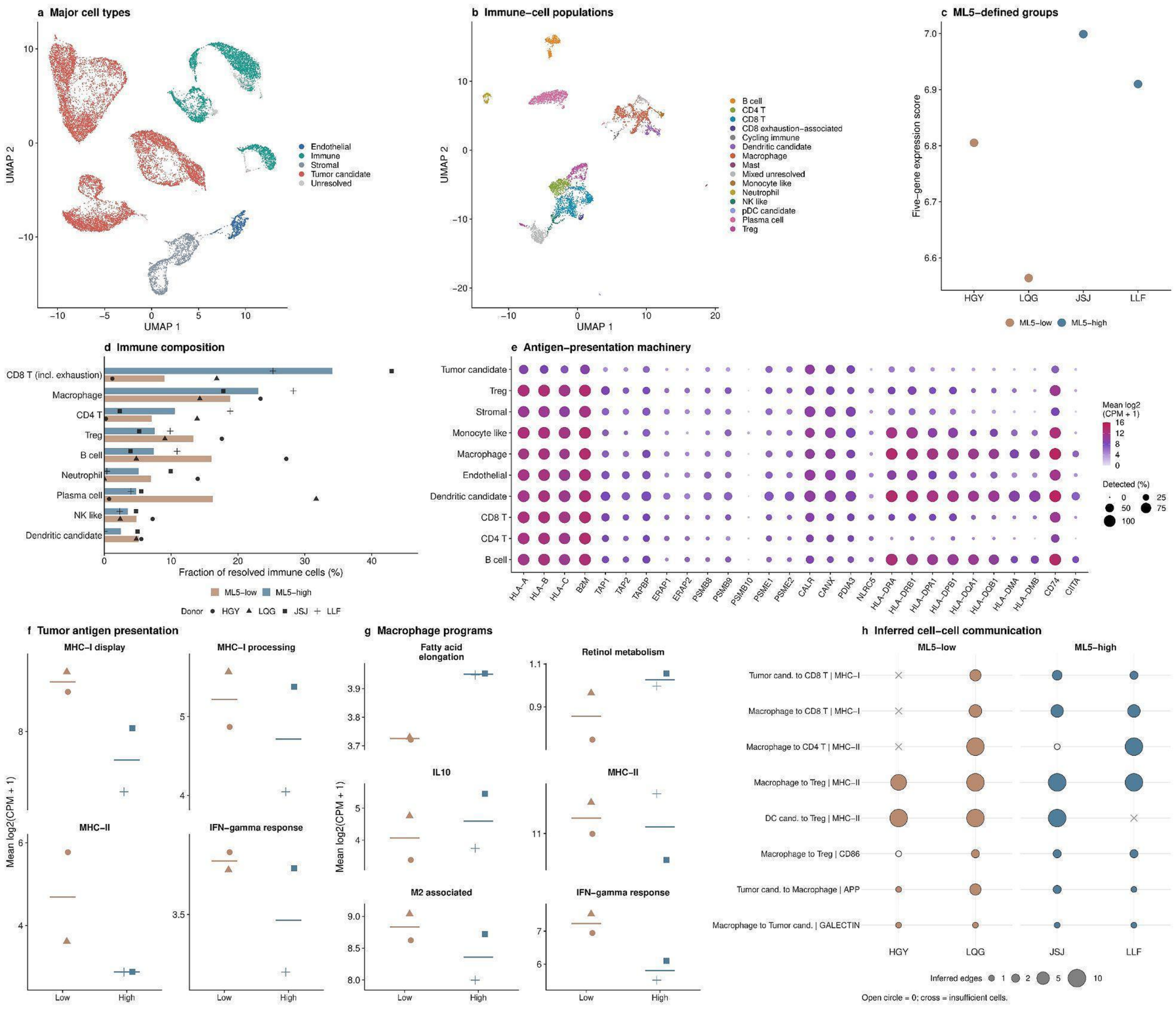
Cell-type localization of antigen-presentation and metabolic programs in 20,202 predicted singlets from four SCLC donors. (a,b) Uniform manifold approximation and projection (UMAP) embeddings of major cell compartments and annotated immune populations. (c) Donor five-gene expression scores and ML5-low or ML5-high group assignments. (d) Fractions of resolved immune cells by population, with donor-level observations and group means. (e) Antigen-presentation machinery by cell type. Color indicates mean log₂(counts per million [CPM] + 1) and dot size indicates the mean percentage detected across eligible donors. (f) Donor-level antigen-presentation and interferon-response scores in tumor-candidate cells. (g) Selected donor-level metabolic and immune programs in macrophages. (h) Inferred ligand–receptor communication edges by donor. Point size indicates the number of inferred edges. Open circles indicate zero edges and crosses indicate insufficient cells.

### 3.8. Exploratory cross-cohort evaluation of progression after chemoimmunotherapy

The exploratory cross-cohort evaluation included 32 patients from IMfirst and 26 from CANTABRICO (Figure 8a). The integrated model did not significantly improve progression-free survival (PFS) discrimination over the clinical baseline in either cohort. In CANTABRICO, the PFS concordance index was 0.575 for the integrated model and 0.503 for the clinical baseline, giving a paired difference of 0.072 (95% bootstrap CI, −0.158 to 0.310). In IMfirst, the corresponding values were 0.584 and 0.491, giving a paired difference of 0.093 (95% bootstrap CI, −0.067 to 0.259) (Figure 8g). The bootstrap confidence intervals were conditional on the fitted models and did not account for uncertainty from refitting the models or reselecting the ridge penalty.

**Figure 8.**
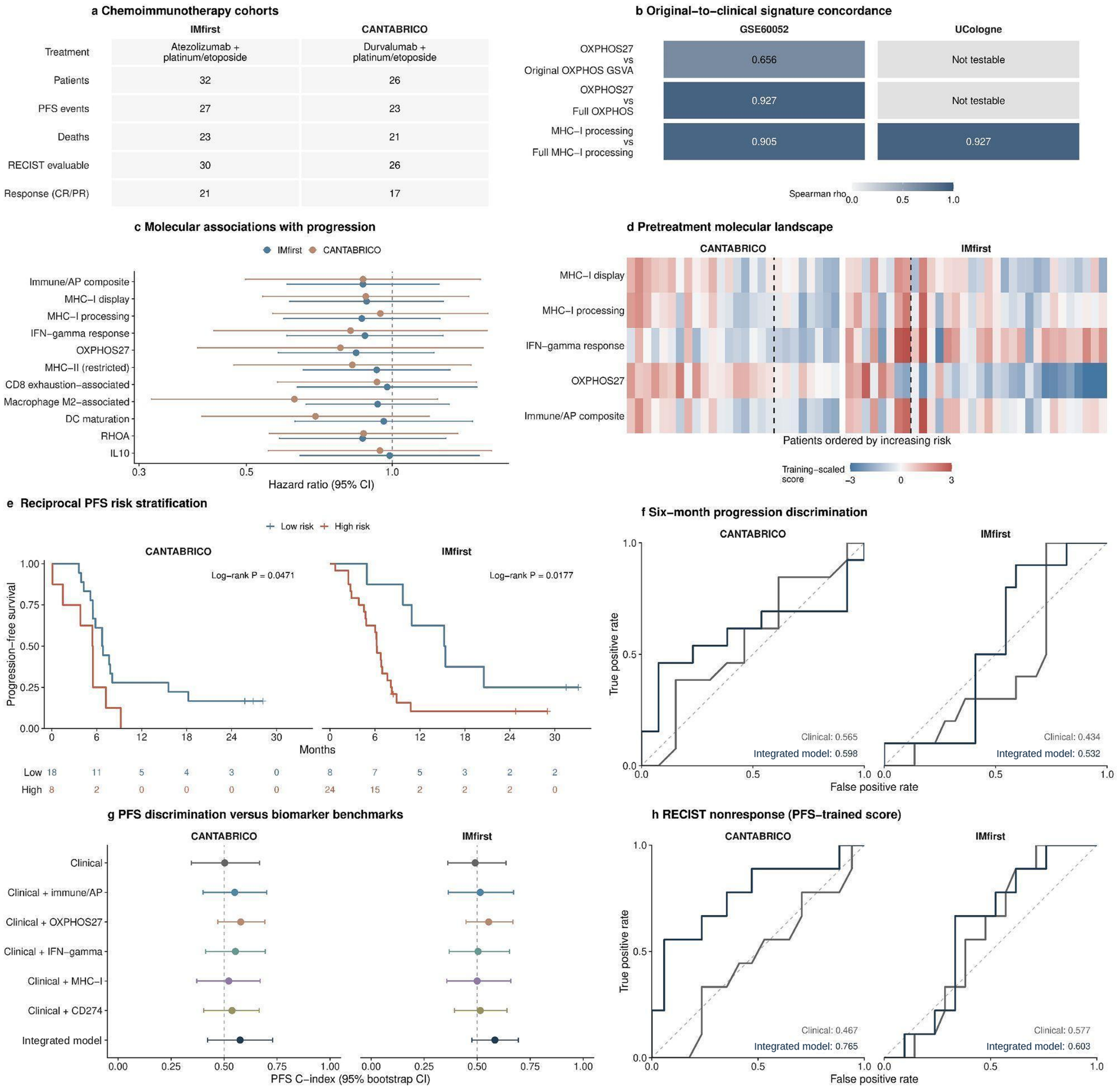
Clinical transfer of transcriptomic signatures to two first-line chemoimmunotherapy cohorts. (a) Characteristics and endpoint counts for IMfirst (n = 32) and CANTABRICO (n = 26). (b) Spearman concordance between original or full signatures and reduced versions used for clinical transfer. OXPHOS denotes oxidative phosphorylation. (c) Associations of individual molecular variables with progression, shown as hazard ratios with 95% CIs. (d) Pretreatment signature scores scaled using training data, with patients ordered by increasing modeled risk. AP denotes antigen presentation. (e) Kaplan–Meier progression-free survival (PFS) curves and numbers at risk after reciprocal cohort transfer. P-values are nominal log-rank comparisons. (f) Receiver operating characteristic (ROC) curves for six-month progression-free survival status for the clinical baseline and the integrated model. (g) PFS concordance indices for the clinical baseline, single-feature comparator models, and the integrated model. The 95% bootstrap confidence intervals are conditional on the fitted models. (h) ROC curves for nonresponse by Response Evaluation Criteria in Solid Tumors (RECIST), using the PFS-trained score. CR and PR denote complete and partial response.

The reduced MHC-I processing score correlated with its full counterpart in the discovery and UCologne cohorts (ρ = 0.905 and 0.927, respectively). In the discovery cohort, OXPHOS27 correlated with the full expression-based oxidative phosphorylation score (ρ = 0.927) and with the original GSVA score (ρ = 0.656) (Figure 8b). None of the 11 individual molecular associations tested for PFS in either clinical cohort met the BH-adjusted P < 0.05 threshold (Figure 8c). Figure 8d shows pretreatment scores ordered by estimated risk. With training-derived cutoffs, patients classified as high risk had shorter PFS in both evaluation cohorts in exploratory comparisons (nominal log-rank P = 0.0471 in CANTABRICO and P = 0.0177 in IMfirst) (Figure 8e).

The integrated model showed limited discrimination of six-month PFS status. AUROC was 0.598 (95% bootstrap CI, 0.357–0.821) in CANTABRICO and 0.532 (95% bootstrap CI, 0.329–0.753) in IMfirst, compared with 0.565 and 0.434 for the clinical baseline, respectively. Both integrated-model intervals included 0.50 (Figure 8f). In the secondary RECIST nonresponse analysis, AUROC for the PFS-trained integrated score was 0.765 in CANTABRICO and 0.603 in IMfirst, compared with 0.467 and 0.577 for the clinical baseline, respectively (Figure 8h).

## 4. Discussion

Pathway-level transcriptional variation distinguished two metabolic groups among SCLC tumors and revealed a recurring association between selected metabolic programs and antigen-presentation gene expression. The most consistent evidence involved lipid, energy, and glycan pathways. The tumor–normal comparison was based on a PCA-selected subset. Excluding tumors nearest to the normal centroid can accentuate apparent separation, so Figure 1 describes the retained specimens. Several associations were detected in both bulk tumors and SCLC cell lines, whereas none of the drug- and retinol-metabolism comparisons met the same criteria in both datasets (Figure 4). Most metabolic group differences also persisted after restriction to tumors with lower estimated immune and stromal contributions (Figure 6). Together, these observations support a relationship between metabolic state and immune-related transcription in SCLC while allowing for contributions from both malignant cells and the tumor microenvironment.

The metabolic groups differed across several pathway classes. Higher retinol, steroid hormone, and cytochrome P450 xenobiotic metabolism scores in M1 contrasted with higher glycan biosynthesis, inositol phosphate metabolism, and lysine degradation scores in M2 (Figure 2). Previous model studies have linked MYC expression to glycolysis and ASCL1-associated states to mitochondrial abundance and oxidative phosphorylation [12,13]. Those studies establish that lineage and oncogenic state can influence metabolism in SCLC. Here, the representation of multiple lineage-marker groups in both M1 and M2 indicates that the metabolic profiles capture variation across the marker-defined categories. The preservation of pathway effect directions in the lower-ESTIMATE subset and concordance for 59 of 75 comparable pathways in UCologne support the stability of the metabolic contrast. For all 75 pathways, the fixed-orientation permutation P-value was 0.029 (BH-adjusted P = 0.058). Allowing either orientation within each permutation yielded BH-adjusted P = 0.116. Moreover, ESTIMATE scores are derived from bulk expression and cannot fully resolve differences in tissue composition [47].

N-glycan biosynthesis was positively associated with both MHC-I processing and display signatures in discovery tumors. This relationship is biologically plausible because N-linked glycans on MHC-I participate in quality control during assembly and peptide loading in the endoplasmic reticulum [54]. Prior experimental work in SCLC has also linked cellular plasticity to changes in antigen presentation [20]. The association with MHC-I processing was present in cell lines and remained positive in the combined subtype-and-composition model. Adjustment for metabolic group alone substantially attenuated it. This model dependence limits inference about the strength of the association within metabolic groups. Direct measurements of glycan structures, surface MHC-I, and peptide presentation would be needed to determine whether the transcriptional relationship is accompanied by altered antigen display. The positive associations with fatty acid elongation, unsaturated fatty acid biosynthesis, and citrate cycle scores also suggest that broader transcriptional states may account for part of the relationship. CCLE support shows that selected associations can occur in SCLC cells outside an intact microenvironment. Other pairs, including those involving retinol metabolism and IL10, may depend more strongly on cell composition, model system, or transcriptional context. The leukocyte results help clarify why an overall label such as immune-rich would obscure differences between the metabolic groups. M2 showed higher estimated resting memory CD4 T-cell and M2 macrophage fractions, while M1 showed higher estimated activated natural killer-cell and regulatory T-cell fractions (Figure 3). These fractions are relative estimates from bulk RNA, so a change in one inferred population can alter the relative contribution of others [40,55]. Pan-cancer expression studies likewise identify recurring immune microenvironment states with clinically relevant differences in their cellular composition [56]. The LM22 M2 macrophage category denotes a reference expression profile, and its abundance estimate does not establish macrophage function. The loss of adjusted significance for the six displayed contrasts in the deconvolution quality-control subset, together with the smaller number of associations retained after composition or group adjustment, indicates that interpretation is strongest at the level of specific pathway–cell pairs.

The single-cell analysis identified antigen-presentation transcripts in both tumor-candidate and immune populations, helping explain why bulk scores can capture multiple biological processes (Figure 7). The differences in tumor-candidate MHC-I display and macrophage fatty acid elongation in the four-donor series are descriptive, with the donor as the unit of analysis [57]. The ML5 groups were defined by the five-gene expression score, and CellChat edges reflect inferred interactions. In the independent Chan atlas [8], none of the eight testable primary comparisons met the BH-adjusted significance threshold, and two monocyte comparisons were untestable. The limited donor series therefore localizes transcripts and generates cell-type-specific hypotheses, while the external analysis leaves the reproducibility of those donor-level associations unresolved.

The five-gene panel summarized the discovery metabolic-group contrast and provided a compact way to compare additional datasets. Its internal discrimination reflects recovery of groups derived from the discovery transcriptome. In UCologne, RHOA provided the clearest concordant gene-level signal. The concordant SCARB2 result depended on a provisional duplicate-symbol mapping, and the remaining genes fell below the evidentiary threshold for replication (Figure 5e). Pathway-level concordance and gene-level replication address different questions. A coordinated pathway shift can persist across cohorts even when individual markers depend on expression coverage or the method used to assign group labels. The five-gene panel is therefore best interpreted as a candidate summary of the discovery groups.

In the exploratory clinical extension, the integrated score did not significantly improve PFS discrimination over the clinical baseline. The PFS concordance indices were 0.575 in CANTABRICO and 0.584 in IMfirst, and both confidence intervals for the increments over baseline included zero. The risk groups showed differences at nominal log-rank thresholds. With 26 and 32 patients, the internal four-fold tuning used roughly six to eight patients per validation fold, limiting the stability of penalty and risk-threshold estimates. Bootstrap intervals were conditional on the fitted models. The estimates and their uncertainty are presented for each evaluation cohort, consistent with transparent reporting principles for prediction models [58]. Six-month discrimination was limited in both cohorts, and discrimination of RECIST nonresponse differed between cohorts (Figure 8). The high concordance of the panel-restricted MHC-I processing score with the full bulk signature supports continuity of that measurement across assays. The more moderate agreement between OXPHOS27 and the original GSVA score indicates that these scores capture overlapping but distinct features of oxidative phosphorylation-related expression. The two single-arm cohorts included only patients receiving chemoimmunotherapy [21], so the outcome analyses estimate associations under treatment. Estimating differential treatment benefit would require a comparator group and a treatment-by-signature interaction analysis.

This study links metabolic pathway heterogeneity in SCLC to specific immune transcriptional programs and identifies where that evidence recurs across datasets. The strongest results are the persistence of the pathway-level metabolic contrast after composition sensitivity analyses and the agreement of selected lipid, energy, and glycan associations across tumors and cell lines. Cell-type localization, candidate-gene transfer, and clinical risk stratification provide complementary evidence with different levels of support. Independent patient cohorts with consistent transcript coverage and paired measurements of cell composition and surface antigen presentation would help determine which of these relationships reflect tumor-cell biology and which are useful for stratifying outcomes.

## 5. Conclusions

Metabolic pathway scoring identified two groups of small cell lung cancer tumors with distinct pathway expression and estimated leukocyte profiles. Most pathway differences persisted in tumors with lower estimated immune and stromal contributions. Selected associations between lipid, energy, and glycan pathways and antigen-presentation transcripts recurred in SCLC cell lines, and single-cell profiles localized antigen-presentation transcripts to tumor-candidate and immune populations. In an exploratory evaluation of two first-line chemoimmunotherapy cohorts, adding transcriptomic signatures did not significantly improve progression-free survival discrimination over the clinical baseline. These findings prioritize specific metabolic–immune relationships for functional investigation, particularly the association between N-glycan biosynthesis and MHC-I antigen processing.

## Supporting information

Source Data Workbooks

## Supplementary Materials

The accompanying archive, *Supplementary Data and Figures.zip*, contains the following supplementary figures and source-data workbooks. Figures 2S and 3S. Metabolic clustering diagnostics and pathway concordance in the University of Cologne cohort (Figure 2S), and CIBERSORT quality control and metabolic–immune correlations before and after adjustment for metabolic group (Figure 3S).

Figures 4S and 4S2–4S4. Sensitivity analyses of metabolic–immune associations and comparison with SCLC cell lines (Figure 4S), selected metabolic pathway and immune-signature correlations in the discovery cohort (Figure 4S2), associations involving estimated immune fractions and antigen-presentation transcripts, including sensitivity to IL10 detection (Figure 4S3), and the provisional University of Cologne comparison under alternative duplicate-gene aggregation rules (Figure 4S4).

Figures 5S and 5S2. Model tuning, feature-selection stability, and sensitivity to gene-symbol mapping (Figure 5S), and pathway enrichment and comparison of candidate-screening strategies (Figure 5S2).

Figures 6S and 6S2. Sensitivity of metabolic grouping and differential expression to estimated tumor composition (Figure 6S), and focused metabolic–immune and antigen-presentation correlations in the lower-ESTIMATE subset (Figure 6S2).

Figures 7S1–7S3. Single-cell quality control and marker-based annotation (Figure 7S1), cellular expression of the five-gene panel, captured-cell composition, and descriptive donor-level associations (Figure 7S2), and independent atlas comparisons, inferred cell–cell signaling, and sensitivity to the denominator used for immune-cell proportions (Figure 7S3).

Figures 8S1–8S3. Assay coverage, overall survival analyses, model calibration, and model diagnostics (Figure 8S1), clinical model sensitivity analyses, bootstrap comparisons, and RECIST nonresponse analyses (Figure 8S2), and exploratory analyses of regional expression from previously published GeoMx profiles (Figure 8S3).

The 13 Excel workbooks contain values used in the plots and supporting statistical outputs. The eight main-figure workbooks are named Figure1_Source_Data.xlsx through Figure8_Source_Data.xlsx. The remaining five are Figure2S_Source_Data.xlsx, Figure3S_Source_Data.xlsx, Figure4S_Source_Data.xlsx, Figure5S_Source_Data.xlsx, and Figure6S_Source_Data.xlsx. Source data for Figures 7S1–7S3 and 8S1–8S3 are included in the corresponding Figure 7 and Figure 8 workbooks.

## Author Contributions

H.T. conducted the study, including conceptualization, methodology, software, formal analysis, data curation, visualization, and manuscript preparation. R.S. handled correspondence and communication with the journal.

## Institutional Review Board Statement

This study was a secondary analysis of publicly available data. No participants were recruited, and no specimens were collected for this study.

## Informed Consent Statement

No participants were recruited for this secondary analysis. Consent procedures for the original studies are described in the source publications.

## Data Availability Statement

The datasets analyzed are available through the Gene Expression Omnibus (GSE60052, GSE319155, GSE261348, and GSE261345), cBioPortal (Small Cell Lung Cancer, U Cologne, Nature 2015), and the Cancer Cell Line Encyclopedia (Broad/MIT SCLC expression data). The Supplementary Data workbooks contain the plotted values, statistical outputs, and source-data notes for the main and supporting analyses.

## References

1. Rudin, C.M.; Brambilla, E.; Faivre-Finn, C.; Sage, J. Small-Cell Lung Cancer. Nat. Rev. Dis. Primers 2021, 7, 3. 10.1038/s41572-020-00235-0.

2. George, J.; Lim, J.S.; Jang, S.J.;, et al. Comprehensive Genomic Profiles of Small Cell Lung Cancer. Nature 2015, 524, 47–53. 10.1038/nature14664.

3. Horn, L.;, et al. First-Line Atezolizumab plus Chemotherapy in Extensive-Stage Small-Cell Lung Cancer. N. Engl. J. Med. 2018, 379, 2220–2229. 10.1056/NEJMoa1809064.

4. Goldman, J.W.;, et al. Durvalumab, with or without Tremelimumab, plus Platinum–Etoposide versus Platinum–Etoposide Alone in First-Line Treatment of Extensive-Stage Small-Cell Lung Cancer (CASPIAN). Lancet Oncol. 2021, 22, 51–65. 10.1016/S1470-2045(20)30539-8.

5. Liu, S.V.; Reck, M.; Mansfield, A.S.;, et al. Updated Overall Survival and PD-L1 Subgroup Analysis of Patients with Extensive-Stage Small-Cell Lung Cancer Treated with Atezolizumab, Carboplatin, and Etoposide (IMpower133). J. Clin. Oncol. 2021, 39, 619–630. 10.1200/JCO.20.01055.

6. Rudin, C.M.;, et al. Molecular Subtypes of Small Cell Lung Cancer: A Synthesis of Human and Mouse Model Data. Nat. Rev. Cancer 2019, 19, 289–297. 10.1038/s41568-019-0133-9.

7. Gay, C.M.;, et al. Patterns of Transcription Factor Programs and Immune Pathway Activation Define Four Major Subtypes of SCLC with Distinct Therapeutic Vulnerabilities. Cancer Cell 2021, 39, 346–360.e7. 10.1016/j.ccell.2020.12.014.

8. Chan, J.M.;, et al. Signatures of Plasticity, Metastasis, and Immunosuppression in an Atlas of Human Small Cell Lung Cancer. Cancer Cell 2021, 39, 1479–1496.e18. 10.1016/j.ccell.2021.09.008.

9. Ireland, A.S.; Micinski, A.M.; Kastner, D.W.;, et al. MYC Drives Temporal Evolution of Small Cell Lung Cancer Subtypes by Reprogramming Neuroendocrine Fate. Cancer Cell 2020, 38, 60–78.e12. 10.1016/j.ccell.2020.05.001.

10. Chen, H.; Deng, C.; Gao, J.;, et al. Integrative Spatial Analysis Reveals Tumor Heterogeneity and Immune Colony Niche Related to Clinical Outcomes in Small Cell Lung Cancer. Cancer Cell 2025, 43, 519–536.e5. 10.1016/j.ccell.2025.01.012.

11. Zhang, J.; Liu, Y.; Yuan, H.; Zhan, N.; Deng, J.; Tang, L.; Li, X.; Liu, Y.; Zhao, W.; Liu, S.; Qi, L. Molecular Phenotypes Stratify Small Cell Lung Cancer for Targeted Therapy and Immunotherapy. Br. J. Cancer 2026, 134, 1633–1645. 10.1038/s41416-026-03390-5.

12. Cargill, K.R.;, et al. Targeting MYC-Enhanced Glycolysis for the Treatment of Small Cell Lung Cancer. Cancer Metab. 2021, 9, 33. 10.1186/s40170-021-00270-9.

13. Solta, A.;, et al. Unveiling the Powerhouse: ASCL1-Driven Small Cell Lung Cancer Is Characterized by Higher Numbers of Mitochondria and Enhanced Oxidative Phosphorylation. Cancer Metab. 2025, 13, 16. 10.1186/s40170-025-00382-6.

14. Wei, F.;, et al. Metabolic Crosstalk in the Tumor Microenvironment Regulates Antitumor Immunosuppression and Immunotherapy Resistance. Cell. Mol. Life Sci. 2021, 78, 173–193. 10.1007/s00018-020-03581-0.

15. O’Sullivan, D.; Sanin, D.E.; Pearce, E.J.; Pearce, E.L. Metabolic Interventions in the Immune Response to Cancer. Nat. Rev. Immunol. 2019, 19, 324–335. 10.1038/s41577-019-0140-9.

16. Chang, C.-H.; Qiu, J.; O’Sullivan, D.;, et al. Metabolic Competition in the Tumor Microenvironment Is a Driver of Cancer Progression. Cell 2015, 162, 1229–1241. 10.1016/j.cell.2015.08.016.

17. Gong, Y.; Ji, P.; Yang, Y.-S.;, et al. Metabolic-Pathway-Based Subtyping of Triple-Negative Breast Cancer Reveals Potential Therapeutic Targets. Cell Metab. 2021, 33, 51–64.e9. 10.1016/j.cmet.2020.10.012.

18. Rohatgi, N.; Ghoshdastider, U.; Baruah, P.; Kulshrestha, T.; Skanderup, A.J. A Pan-Cancer Metabolic Atlas of the Tumor Microenvironment. Cell Rep. 2022, 39, 110800. 10.1016/j.celrep.2022.110800.

19. Neefjes, J.; Jongsma, M.L.M.; Paul, P.; Bakke, O. Towards a Systems Understanding of MHC Class I and MHC Class II Antigen Presentation. Nat. Rev. Immunol. 2011, 11, 823–836. 10.1038/nri3084.

20. Mahadevan, N.R.; Knelson, E.H.; Wolff, J.O.;, et al. Intrinsic Immunogenicity of Small Cell Lung Carcinoma Revealed by Its Cellular Plasticity. Cancer Discov. 2021, 11, 1952–1969. 10.1158/2159-8290.CD-20-0913.

21. Peressini, M.;, et al. Spatially Preserved Multi-Region Transcriptomic Subtyping and Biomarkers of Chemoimmunotherapy Outcome in Extensive-Stage Small Cell Lung Cancer. Clin. Cancer Res. 2024, 30, 3036–3049. 10.1158/1078-0432.CCR-24-0104.

22. National Center for Biotechnology Information. Gene Expression Omnibus Series GSE60052. https://www.ncbi.nlm.nih.gov/geo/query/acc.cgi?acc=GSE60052.

23. Jiang, L.; Huang, J.; Higgs, B.W.;, et al. Genomic Landscape Survey Identifies SRSF1 as a Key Oncodriver in Small Cell Lung Cancer. PLoS Genet. 2016, 12, e1005895. 10.1371/journal.pgen.1005895.

24. Cerami, E.; Gao, J.; Dogrusoz, U.;, et al. The cBio Cancer Genomics Portal: An Open Platform for Exploring Multidimensional Cancer Genomics Data. Cancer Discov. 2012, 2, 401–404. 10.1158/2159-8290.CD-12-0095.

25. Barretina, J.; Caponigro, G.; Stransky, N.;, et al. The Cancer Cell Line Encyclopedia Enables Predictive Modelling of Anticancer Drug Sensitivity. Nature 2012, 483, 603–607. 10.1038/nature11003.

26. Ghandi, M.; Huang, F.W.; Jané-Valbuena, J.;, et al. Next-Generation Characterization of the Cancer Cell Line Encyclopedia. Nature 2019, 569, 503–508. 10.1038/s41586-019-1186-3.

27. Huang, J.; Zhang, Z.; Cai, G.;, et al. Single-Cell Profiling of Tumor Lineage Plasticity and the Immune Microenvironment in Transformed Small Cell Lung Cancer. J. Transl. Med. 2026. 10.1186/s12967-026-07940-6.

28. Love, M.I.; Huber, W.; Anders, S. Moderated Estimation of Fold Change and Dispersion for RNA-seq Data with DESeq2. Genome Biol. 2014, 15, 550. 10.1186/s13059-014-0550-8.

29. Benjamini, Y.; Hochberg, Y. Controlling the False Discovery Rate: A Practical and Powerful Approach to Multiple Testing. J. R. Stat. Soc. Ser. B 1995, 57, 289–300. 10.1111/j.2517-6161.1995.tb02031.x.

30. Subramanian, A.; Tamayo, P.; Mootha, V.K.;, et al. Gene Set Enrichment Analysis: A Knowledge-Based Approach for Interpreting Genome-Wide Expression Profiles. Proc. Natl. Acad. Sci. USA 2005, 102, 15545–15550. 10.1073/pnas.0506580102.

31. Korotkevich, G.; Sukhov, V.; Budin, N.; Shpak, B.; Artyomov, M.N.; Sergushichev, A. Fast Gene Set Enrichment Analysis. bioRxiv 2021, preprint. 10.1101/060012.

32. Kanehisa, M.; Furumichi, M.; Sato, Y.; Matsuura, Y.; Ishiguro-Watanabe, M. KEGG: Biological Systems Database as a Model of the Real World. Nucleic Acids Res. 2025, 53, D672–D677. 10.1093/nar/gkae909.

33. The Gene Ontology Consortium The Gene Ontology Resource: Enriching a GOld Mine. Nucleic Acids Res. 2021, 49, D325–D334. 10.1093/nar/gkaa1113.

34. Milacic, M.; Beavers, D.; Conley, P.;, et al. The Reactome Pathway Knowledgebase 2024. Nucleic Acids Res. 2024, 52, D672–D678. 10.1093/nar/gkad1025.

35. Wu, T.; Hu, E.; Xu, S.;, et al. clusterProfiler 4.0: A Universal Enrichment Tool for Interpreting Omics Data. Innovation 2021, 2, 100141. 10.1016/j.xinn.2021.100141.

36. Yu, G.; He, Q.-Y. ReactomePA: An R/Bioconductor Package for Reactome Pathway Analysis and Visualization. Mol. BioSyst. 2016, 12, 477–479. 10.1039/C5MB00663E.

37. Hänzelmann, S.; Castelo, R.; Guinney, J. GSVA: Gene Set Variation Analysis for Microarray and RNA-Seq Data. BMC Bioinformatics 2013, 14, 7. 10.1186/1471-2105-14-7.

38. Wilkerson, M.D.; Hayes, D.N. ConsensusClusterPlus: A Class Discovery Tool with Confidence Assessments and Item Tracking. Bioinformatics 2010, 26, 1572–1573. 10.1093/bioinformatics/btq170.

39. Charrad, M.; Ghazzali, N.; Boiteau, V.; Niknafs, A. NbClust: An R Package for Determining the Relevant Number of Clusters in a Data Set. J. Stat. Softw. 2014, 61, 1–36. 10.18637/jss.v061.i06.

40. Newman, A.M.; Liu, C.L.; Green, M.R.;, et al. Robust Enumeration of Cell Subsets from Tissue Expression Profiles. Nat. Methods 2015, 12, 453–457. 10.1038/nmeth.3337.

41. Ritchie, M.E.; Phipson, B.; Wu, D.; et al. limma Powers Differential Expression Analyses for RNA-Sequencing and Microarray Studies. Nucleic Acids Res. 2015, 43, e47. 10.1093/nar/gkv007.

42. Varma, S.; Simon, R. Bias in Error Estimation When Using Cross-Validation for Model Selection. BMC Bioinform. 2006, 7, 91. 10.1186/1471-2105-7-91.

43. Tibshirani, R. Regression Shrinkage and Selection via the Lasso. J. R. Stat. Soc. Ser. B 1996, 58, 267–288. 10.1111/j.2517-6161.1996.tb02080.x.

44. Guyon, I.; Weston, J.; Barnhill, S.; Vapnik, V. Gene Selection for Cancer Classification Using Support Vector Machines. Mach. Learn. 2002, 46, 389–422. 10.1023/A:1012487302797.

45. Breiman, L. Random Forests. Mach. Learn. 2001, 45, 5–32. 10.1023/A:1010933404324.

46. Kursa, M.B.; Rudnicki, W.R. Feature Selection with the Boruta Package. J. Stat. Softw. 2010, 36, 1–13. 10.18637/jss.v036.i11.

47. Yoshihara, K.; Shahmoradgoli, M.; Martínez, E.;, et al. Inferring Tumour Purity and Stromal and Immune Cell Admixture from Expression Data. Nat. Commun. 2013, 4, 2612. 10.1038/ncomms3612.

48. Hao, Y.; Hao, S.; Andersen-Nissen, E.;, et al. Integrated Analysis of Multimodal Single-Cell Data. Cell 2021, 184, 3573–3587.e29. 10.1016/j.cell.2021.04.048.

49. Germain, P.-L.; Lun, A.; Garcia Meixide, C.; Macnair, W.; Robinson, M.D. Doublet Identification in Single-Cell Sequencing Data Using scDblFinder. F1000Research 2021, 10, 979. 10.12688/f1000research.73600.2.

50. Jin, S.; Guerrero-Juarez, C.F.; Zhang, L.;, et al. Inference and Analysis of Cell-Cell Communication Using CellChat. Nat. Commun. 2021, 12, 1088. 10.1038/s41467-021-21246-9.

51. Eisenhauer, E.A.; Therasse, P.; Bogaerts, J.;, et al. New Response Evaluation Criteria in Solid Tumours: Revised RECIST Guideline (Version 1.1). Eur. J. Cancer 2009, 45, 228–247. 10.1016/j.ejca.2008.10.026.

52. Cox, D.R. Regression Models and Life-Tables. J. R. Stat. Soc. Ser. B 1972, 34, 187–220. 10.1111/j.2517-6161.1972.tb00899.x.

53. Kaplan, E.L.; Meier, P. Nonparametric Estimation from Incomplete Observations. J. Am. Stat. Assoc. 1958, 53, 457–481. 10.1080/01621459.1958.10501452.

54. Domnick, A.; Winter, C.; Sušac, L.; Hennecke, L.; Hensen, M.; Zitzmann, N.; Trowitzsch, S.; Thomas, C.; Tampé, R. Molecular Basis of MHC I Quality Control in the Peptide Loading Complex. Nat. Commun. 2022, 13, 4701. 10.1038/s41467-022-32384-z.

55. Newman, A.M.; Steen, C.B.; Liu, C.L.;, et al. Determining Cell Type Abundance and Expression from Bulk Tissues with Digital Cytometry. Nat. Biotechnol. 2019, 37, 773–782. 10.1038/s41587-019-0114-2.

56. Bagaev, A.; Kotlov, N.; Nomie, K.;, et al. Conserved Pan-Cancer Microenvironment Subtypes Predict Response to Immunotherapy. Cancer Cell 2021, 39, 845–865.e7. 10.1016/j.ccell.2021.04.014.

57. Squair, J.W.; Gautier, M.; Kathe, C.;, et al. Confronting False Discoveries in Single-Cell Differential Expression. Nat. Commun. 2021, 12, 5692. 10.1038/s41467-021-25960-2.

58. Collins, G.S.; Reitsma, J.B.; Altman, D.G.; Moons, K.G.M. Transparent Reporting of a Multivariable Prediction Model for Individual Prognosis or Diagnosis (TRIPOD): The TRIPOD Statement. Ann. Intern. Med. 2015, 162, 55–63. 10.7326/M14-0697.

