## Supplementary Figures for "Metabolic–Immune Signatures for Progression Risk Stratification in Small Cell Lung Cancer Following Chemoimmunotherapy": Figure4S4.pdf

### Provisional Cologne comparison: gene identifiers unresolved

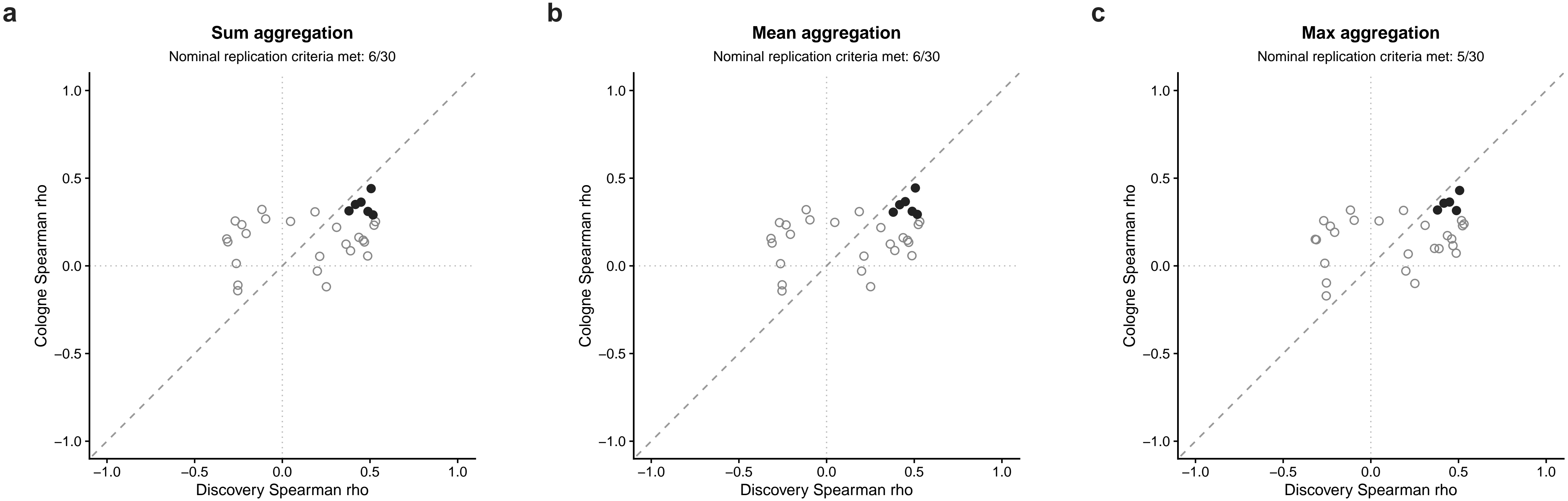


Filled points: BH significant in both and same sign; mapping not independently resolved.
