## Supplementary figures and images for "Metabolic–Immune Signatures for Progression Risk Stratification in Small Cell Lung Cancer Following Chemoimmunotherapy"

### Figure2S.pdf

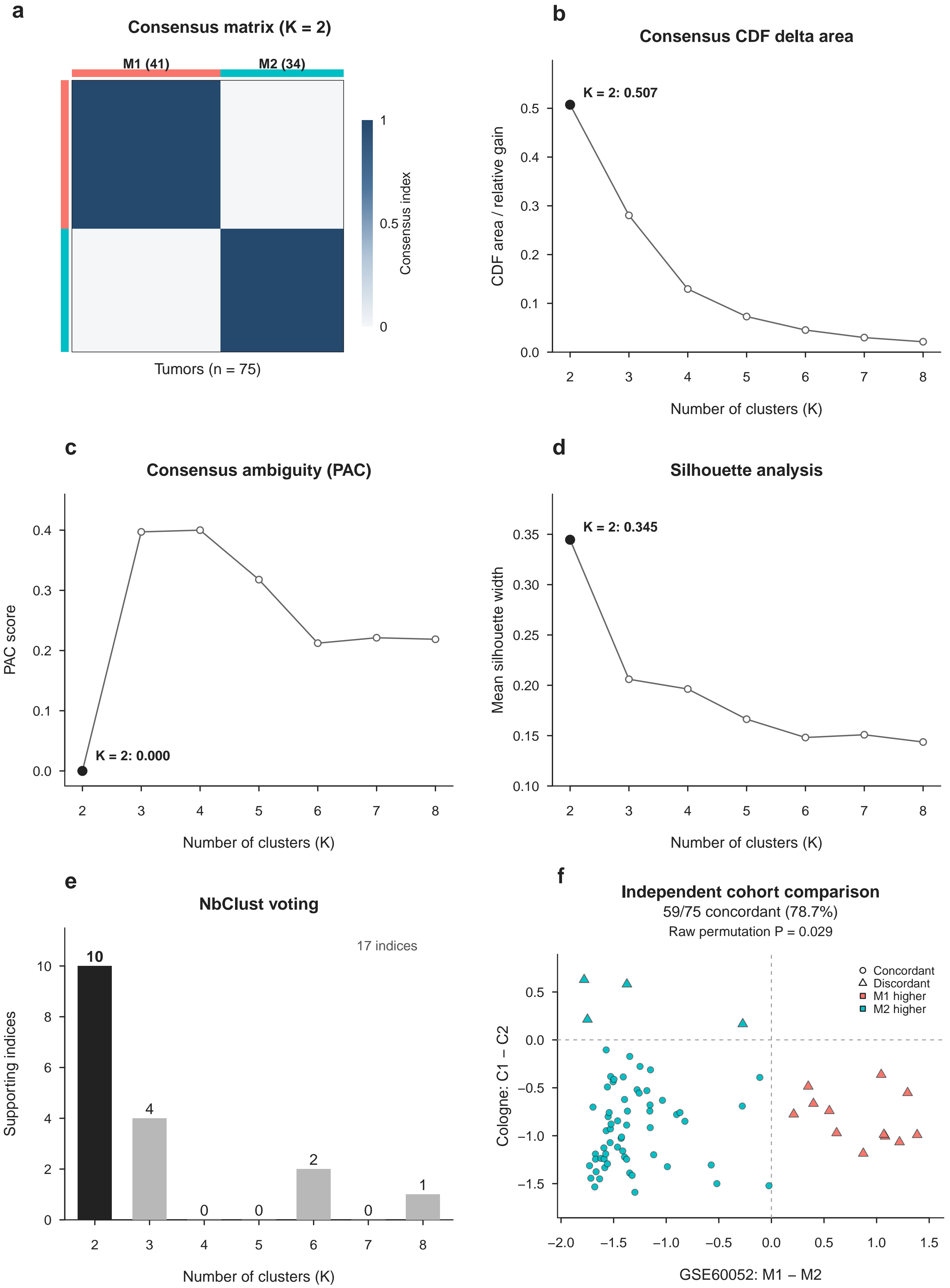

a
Consensus matrix (K = 2)
M1 (41)
M2 (34)
1
0.5
0
Consensus index
Tumors (n = 75)
b
Consensus CDF delta area
K = 2: 0.507
CDF area / relative gain
0.5
0.4
0.3
0.2
0.1
0.0
2 3 4 5 6 7 8
Number of clusters (K)
c
Consensus ambiguity (PAC)
K = 2: 0.000
PAC score
0.4
0.3
0.2
0.1
0.0
2 3 4 5 6 7 8
Number of clusters (K)
d
Silhouette analysis
K = 2: 0.345
Mean silhouette width
0.35
0.30
0.25
0.20
0.15
0.10
2 3 4 5 6 7 8
Number of clusters (K)
e
NbClust voting
17 indices
Supporting indices
10
8
6
4
2
0
10 4 0 0 2 0 1
2 3 4 5 6 7 8
Number of clusters (K)
f
Independent cohort comparison
59/75 concordant (78.7%)
Raw permutation P = 0.029
Concordant
Discordant
M1 higher
M2 higher
Cologne: C1 – C2
0.5
0.0
−0.5
−1.0
−1.5
−2.0 −1.5 −1.0 −0.5 0.0 0.5 1.0 1.5
GSE60052: M1 – M2

### Figure3S.pdf

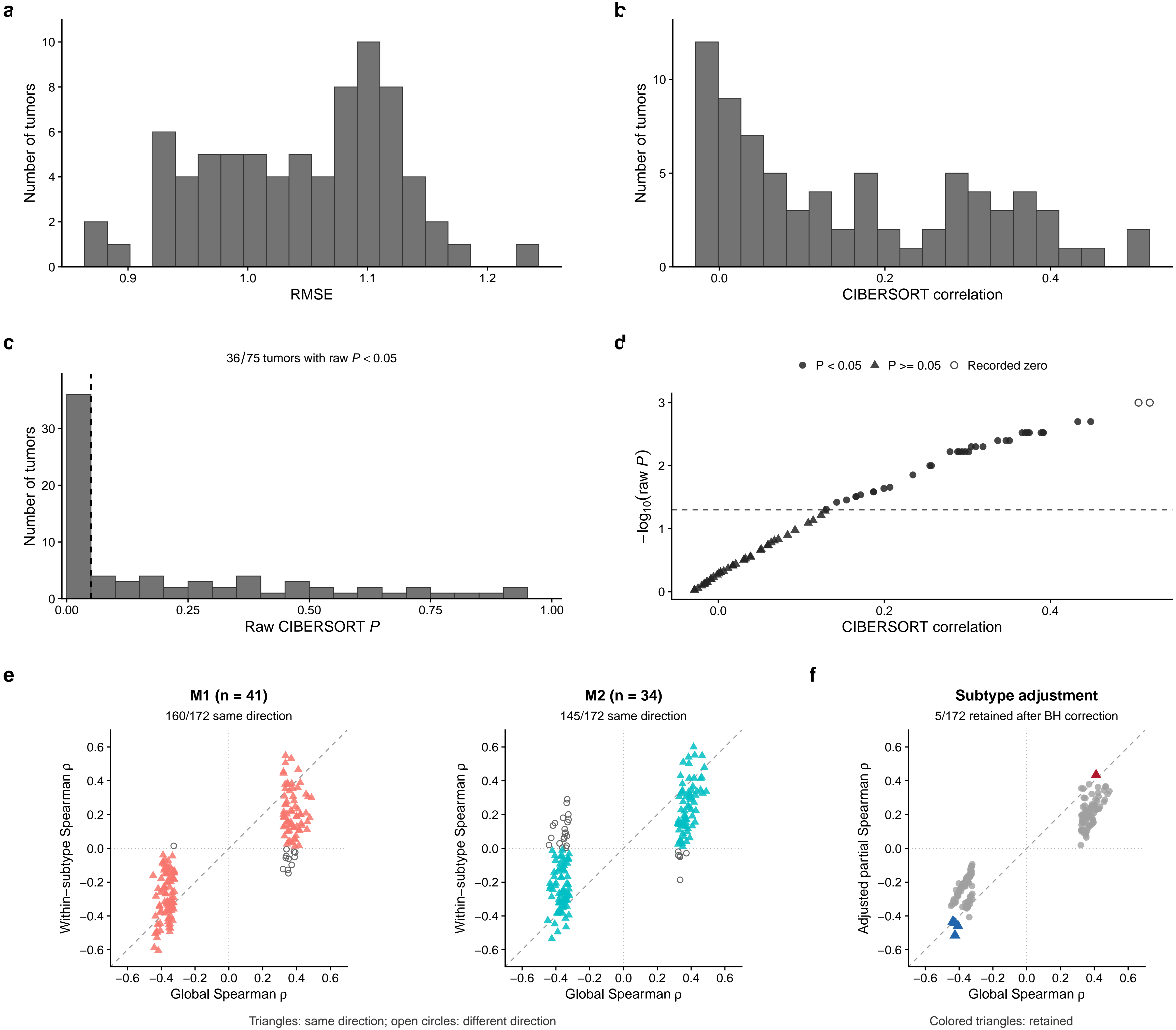

a
Number of tumors
0 2 4 6 8 10
0.9 1.0 1.1 1.2
RMSE

b
Number of tumors
0 5 10
0.0 0.2 0.4
CIBERSORT correlation

c
36/75 tumors with raw $P < 0.05$
Number of tumors
0 10 20 30
0.00 0.25 0.50 0.75 1.00
Raw CIBERSORT $P$

d
P < 0.05
P >= 0.05
Recorded zero
$-\log_{10}(\text{raw } P)$
0 1 2 3
0.0 0.2 0.4
CIBERSORT correlation

e
M1 (n = 41)
160/172 same direction
Within−subtype Spearman ρ
−0.6 −0.4 −0.2 0.0 0.2 0.4 0.6
−0.6 −0.4 −0.2 0.0 0.2 0.4 0.6
Global Spearman ρ
M2 (n = 34)
145/172 same direction
Within−subtype Spearman ρ
−0.6 −0.4 −0.2 0.0 0.2 0.4 0.6
−0.6 −0.4 −0.2 0.0 0.2 0.4 0.6
Global Spearman ρ
Triangles: same direction; open circles: different direction

f
Subtype adjustment
5/172 retained after BH correction
Adjusted partial Spearman ρ
−0.6 −0.4 −0.2 0.0 0.2 0.4 0.6
−0.6 −0.4 −0.2 0.0 0.2 0.4 0.6
Global Spearman ρ
Colored triangles: retained

### Figure4S2.pdf

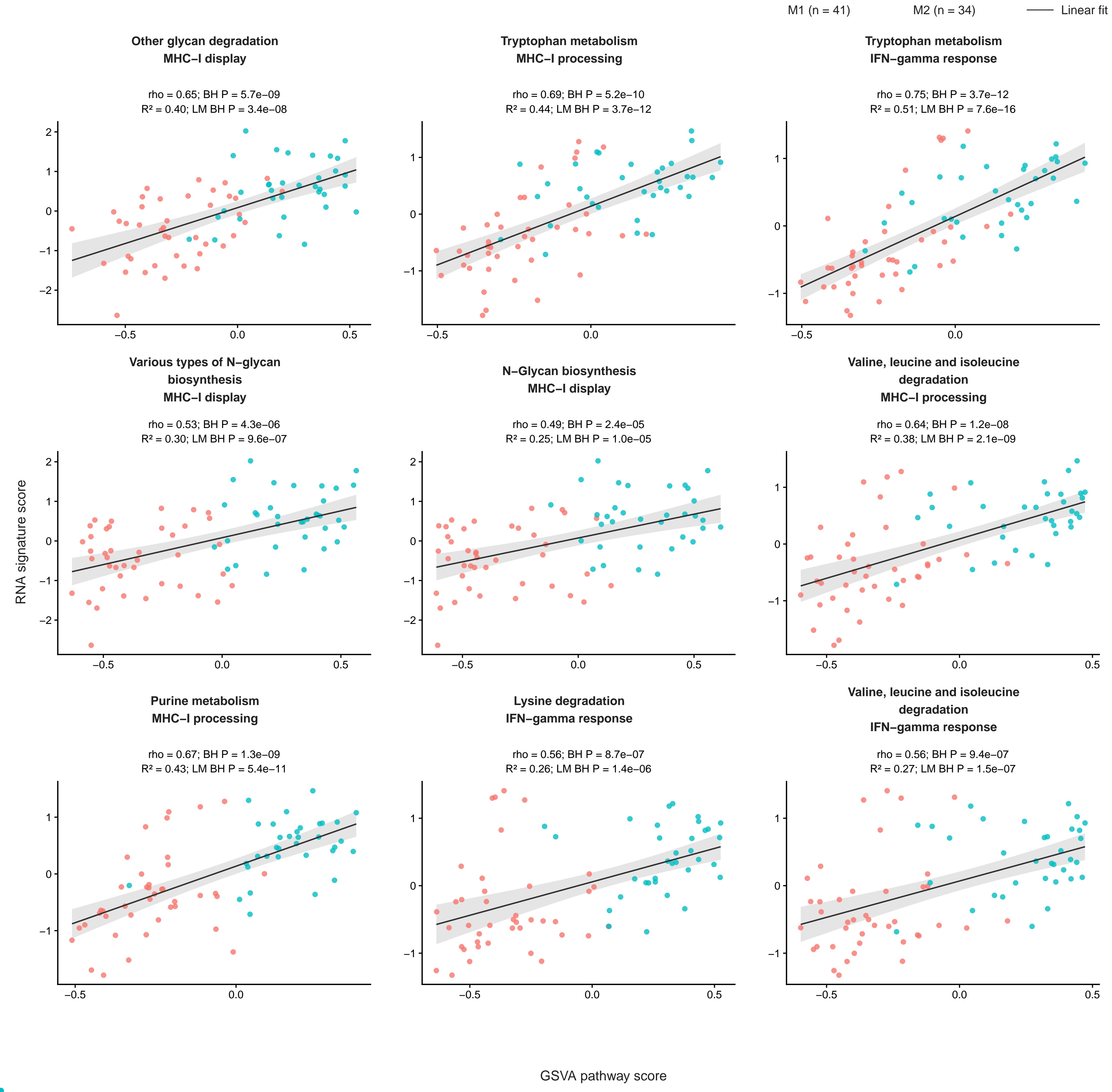

M1 (n = 41)
M2 (n = 34)
Linear fit
RNA signature score
GSVA pathway score

Other glycan degradation
MHC–I display
rho = 0.65; BH P = 5.7e–09
$R^2$ = 0.40; LM BH P = 3.4e–08
2
1
0
–1
–2
–0.5
0.0
0.5

Tryptophan metabolism
MHC–I processing
rho = 0.69; BH P = 5.2e–10
$R^2$ = 0.44; LM BH P = 3.7e–12
1
0
–1
–0.5
0.0

Tryptophan metabolism
IFN–gamma response
rho = 0.75; BH P = 3.7e–12
$R^2$ = 0.51; LM BH P = 7.6e–16
1
0
–1
–0.5
0.0

Various types of N–glycan
biosynthesis
MHC–I display
rho = 0.53; BH P = 4.3e–06
$R^2$ = 0.30; LM BH P = 9.6e–07
2
1
0
–1
–2
–0.5
0.0
0.5

N–Glycan biosynthesis
MHC–I display
rho = 0.49; BH P = 2.4e–05
$R^2$ = 0.25; LM BH P = 1.0e–05
2
1
0
–1
–2
–0.5
0.0
0.5

Valine, leucine and isoleucine
degradation
MHC–I processing
rho = 0.64; BH P = 1.2e–08
$R^2$ = 0.38; LM BH P = 2.1e–09
1
0
–1
–0.5
0.0
0.5

Purine metabolism
MHC–I processing
rho = 0.67; BH P = 1.3e–09
$R^2$ = 0.43; LM BH P = 5.4e–11
1
0
–1
–0.5
0.0

Lysine degradation
IFN–gamma response
rho = 0.56; BH P = 8.7e–07
$R^2$ = 0.26; LM BH P = 1.4e–06
1
0
–1
–0.5
0.0
0.5

Valine, leucine and isoleucine
degradation
IFN–gamma response
rho = 0.56; BH P = 9.4e–07
$R^2$ = 0.27; LM BH P = 1.5e–07
1
0
–1
–0.5
0.0
0.5

### Figure4S3.pdf

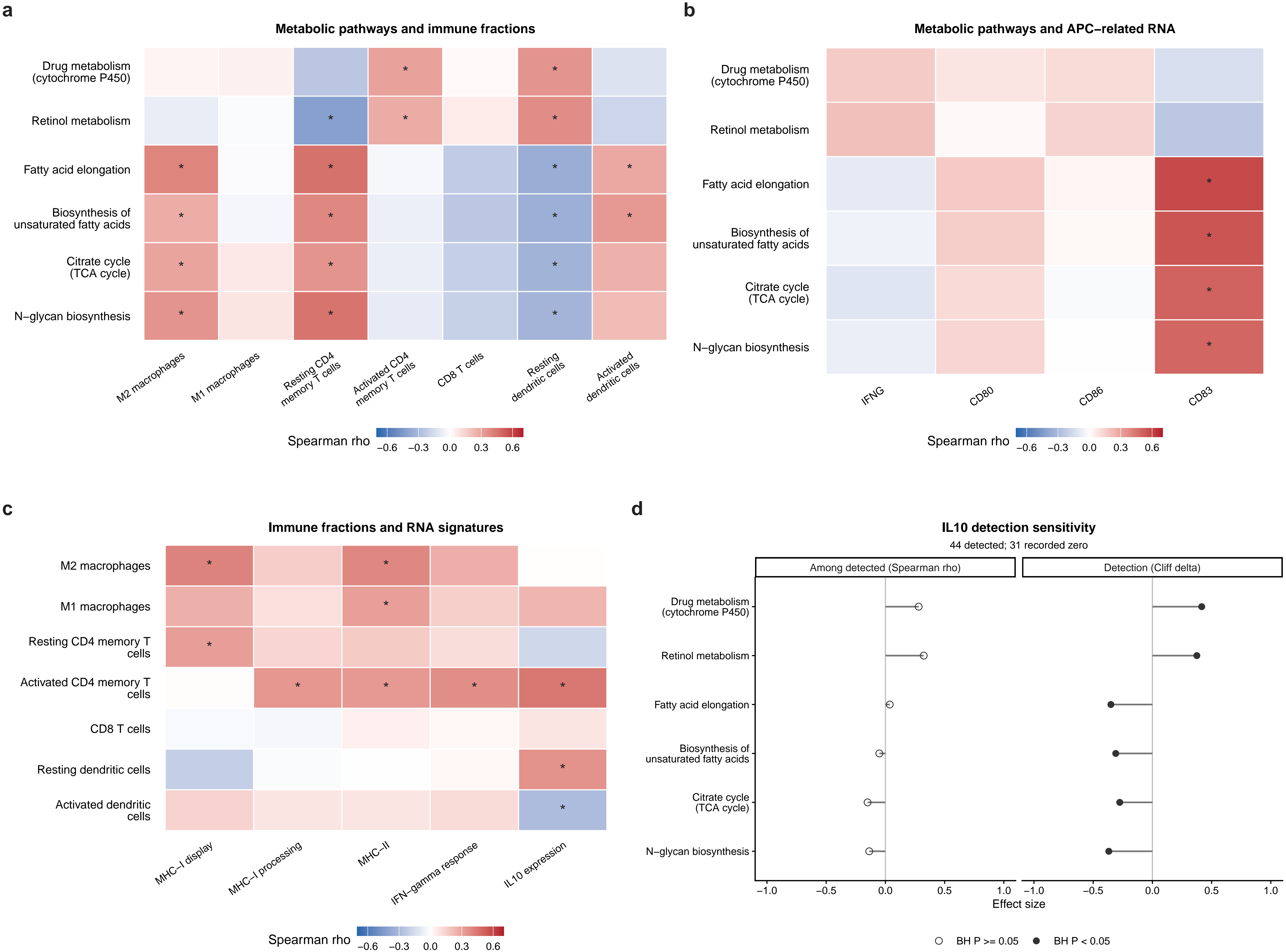


* BH−adjusted P < 0.05 within each heatmap test family

### Figure4S.pdf

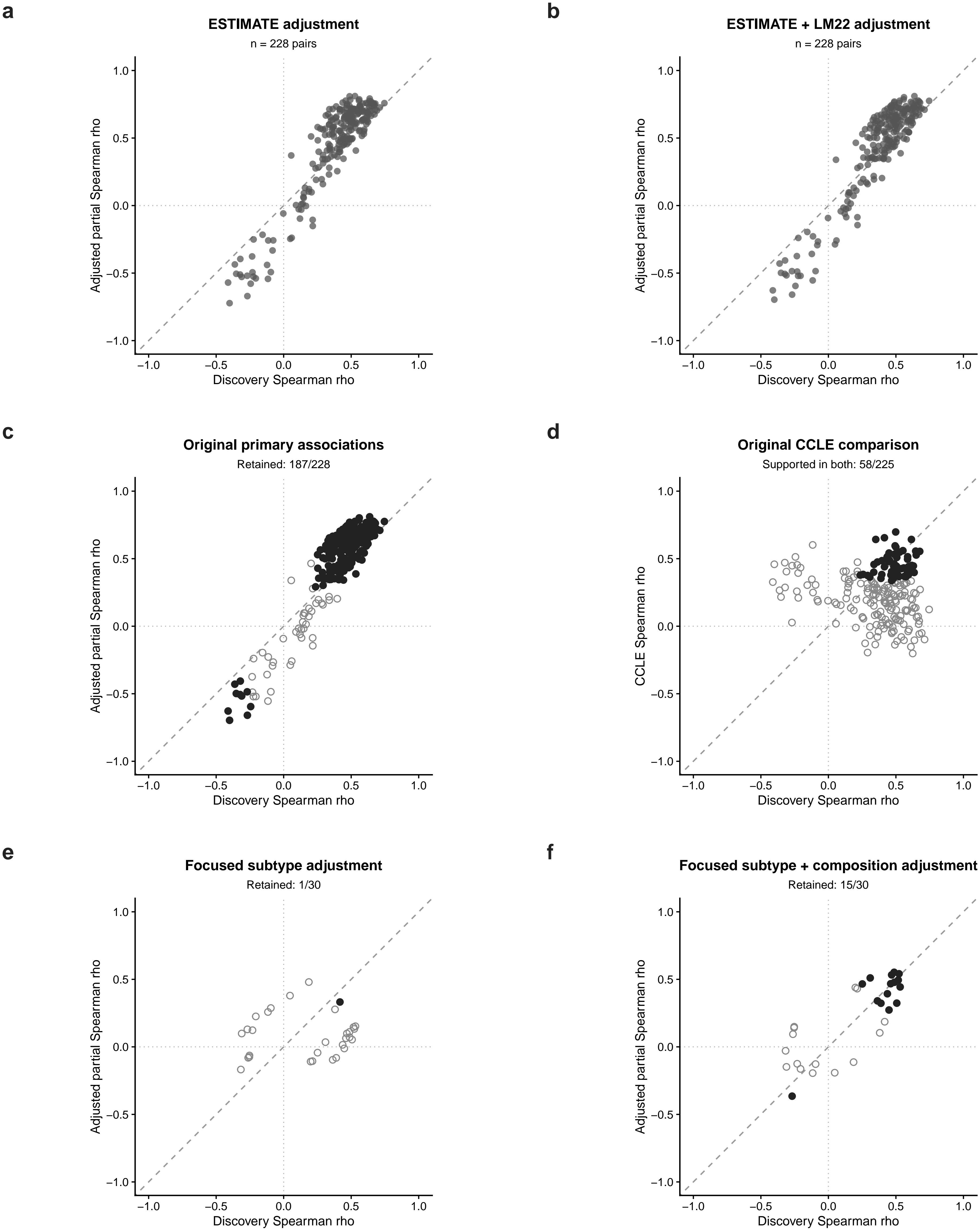

a
ESTIMATE adjustment
n = 228 pairs
Adjusted partial Spearman rho
1.0
0.5
0.0
−0.5
−1.0
−1.0 −0.5 0.0 0.5 1.0
Discovery Spearman rho

b
ESTIMATE + LM22 adjustment
n = 228 pairs
Adjusted partial Spearman rho
1.0
0.5
0.0
−0.5
−1.0
−1.0 −0.5 0.0 0.5 1.0
Discovery Spearman rho

c
Original primary associations
Retained: 187/228
Adjusted partial Spearman rho
1.0
0.5
0.0
−0.5
−1.0
−1.0 −0.5 0.0 0.5 1.0
Discovery Spearman rho

d
Original CCLE comparison
Supported in both: 58/225
CCLE Spearman rho
1.0
0.5
0.0
−0.5
−1.0
−1.0 −0.5 0.0 0.5 1.0
Discovery Spearman rho

e
Focused subtype adjustment
Retained: 1/30
Adjusted partial Spearman rho
1.0
0.5
0.0
−0.5
−1.0
−1.0 −0.5 0.0 0.5 1.0
Discovery Spearman rho

f
Focused subtype + composition adjustment
Retained: 15/30
Adjusted partial Spearman rho
1.0
0.5
0.0
−0.5
−1.0
−1.0 −0.5 0.0 0.5 1.0
Discovery Spearman rho

### Figure5S2.pdf

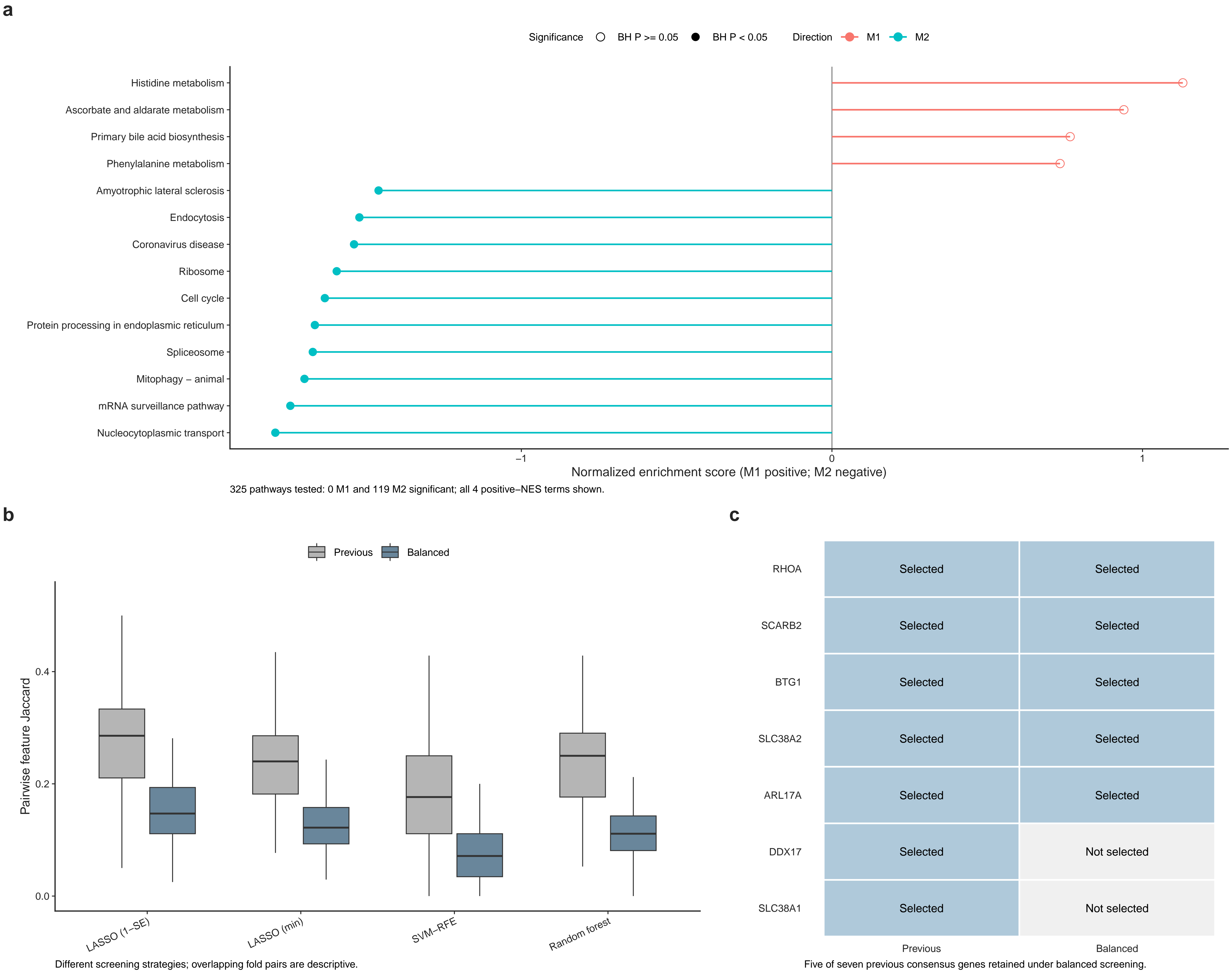


a
Significance
BH P >= 0.05
BH P < 0.05
Direction
M1
M2
Histidine metabolism
Ascorbate and aldarate metabolism
Primary bile acid biosynthesis
Phenylalanine metabolism
Amyotrophic lateral sclerosis
Endocytosis
Coronavirus disease
Ribosome
Cell cycle
Protein processing in endoplasmic reticulum
Spliceosome
Mitophagy – animal
mRNA surveillance pathway
Nucleocytoplasmic transport
–1
0
1
Normalized enrichment score (M1 positive; M2 negative)
325 pathways tested: 0 M1 and 119 M2 significant; all 4 positive–NES terms shown.
b
Previous
Balanced
Pairwise feature Jaccard
0.4
0.2
0.0
LASSO (1–SE)
LASSO (min)
SVM–RFE
Random forest
Different screening strategies; overlapping fold pairs are descriptive.
c
RHOA Selected Selected
SCARB2 Selected Selected
BTG1 Selected Selected
SLC38A2 Selected Selected
ARL17A Selected Selected
DDX17 Selected Not selected
SLC38A1 Selected Not selected
Previous
Balanced
Five of seven previous consensus genes retained under balanced screening.

### Figure5S.pdf

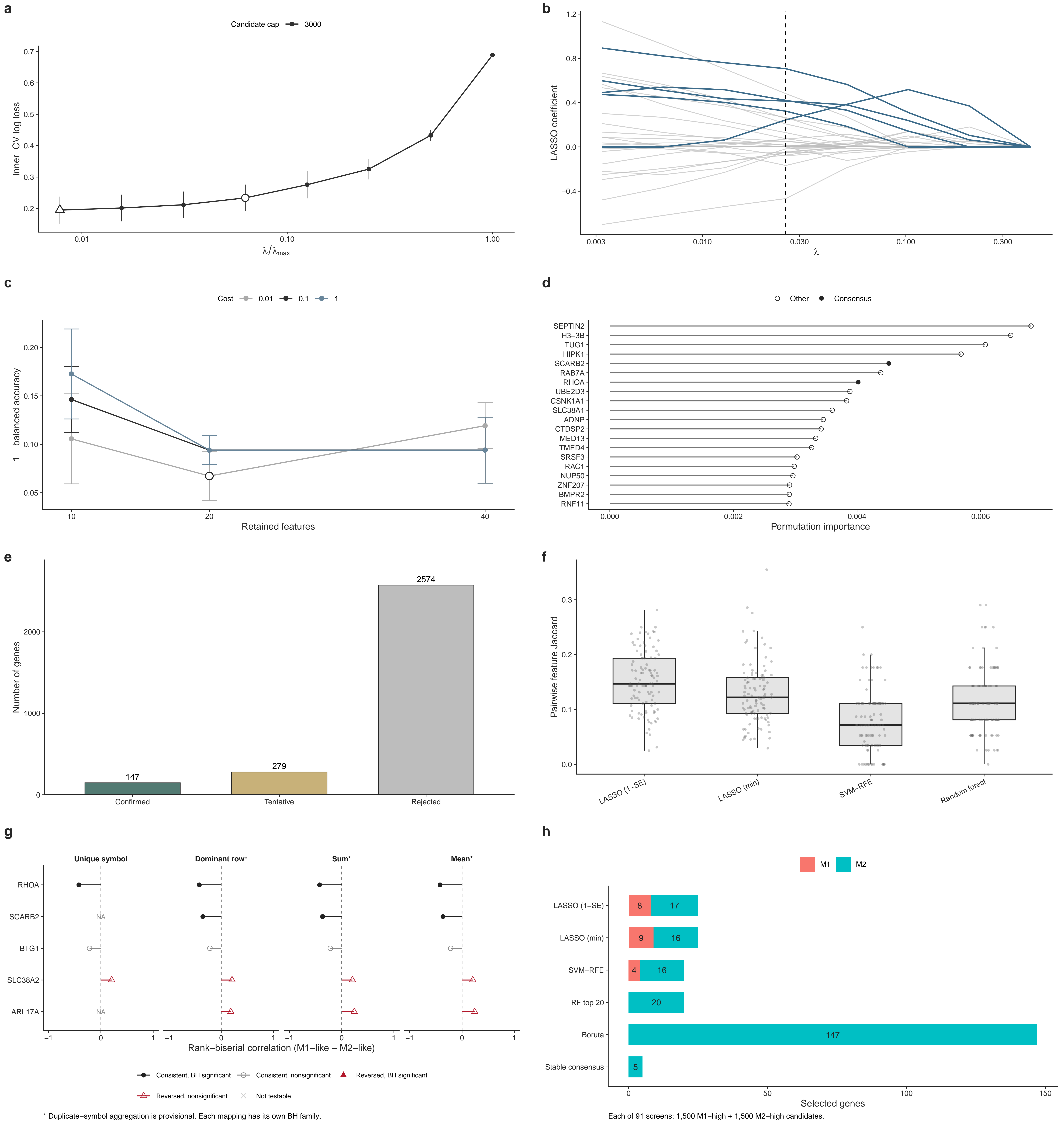

a
Candidate cap
3000
Inner−CV log loss
0.7
0.6
0.5
0.4
0.3
0.2
0.01
0.10
1.00
$\lambda/\lambda_{max}$

b
LASSO coefficient
1.2
0.8
0.4
0.0
−0.4
0.003
0.010
0.030
0.100
0.300
$\lambda$

c
Cost
0.01
0.1
1
1 − balanced accuracy
0.20
0.15
0.10
0.05
10
20
40
Retained features

d
Other
Consensus
SEPTIN2
H3−3B
TUG1
HIPK1
SCARB2
RAB7A
RHOA
UBE2D3
CSNK1A1
SLC38A1
ADNP
CTDSP2
MED13
TMED4
SRSF3
RAC1
NUP50
ZNF207
BMPR2
RNF11
0.000
0.002
0.004
0.006
Permutation importance

e
Number of genes
2000
1000
0
147
279
2574
Confirmed
Tentative
Rejected

f
Pairwise feature Jaccard
0.3
0.2
0.1
0.0
LASSO (1−SE)
LASSO (min)
SVM−RFE
Random forest

g
Unique symbol
Dominant row*
Sum*
Mean*
RHOA
SCARB2
BTG1
SLC38A2
ARL17A
NA
NA
−1
0
1
−1
0
1
−1
0
1
−1
0
1
Rank−biserial correlation (M1−like − M2−like)
Consistent, BH significant
Consistent, nonsignificant
Reversed, BH significant
Reversed, nonsignificant
Not testable
* Duplicate−symbol aggregation is provisional. Each mapping has its own BH family.

h
M1
M2
LASSO (1−SE)
8
17
LASSO (min)
9
16
SVM−RFE
4
16
RF top 20
20
Boruta
147
Stable consensus
5
0
50
100
150
Selected genes
Each of 91 screens: 1,500 M1−high + 1,500 M2−high candidates.

### Figure6S2.pdf

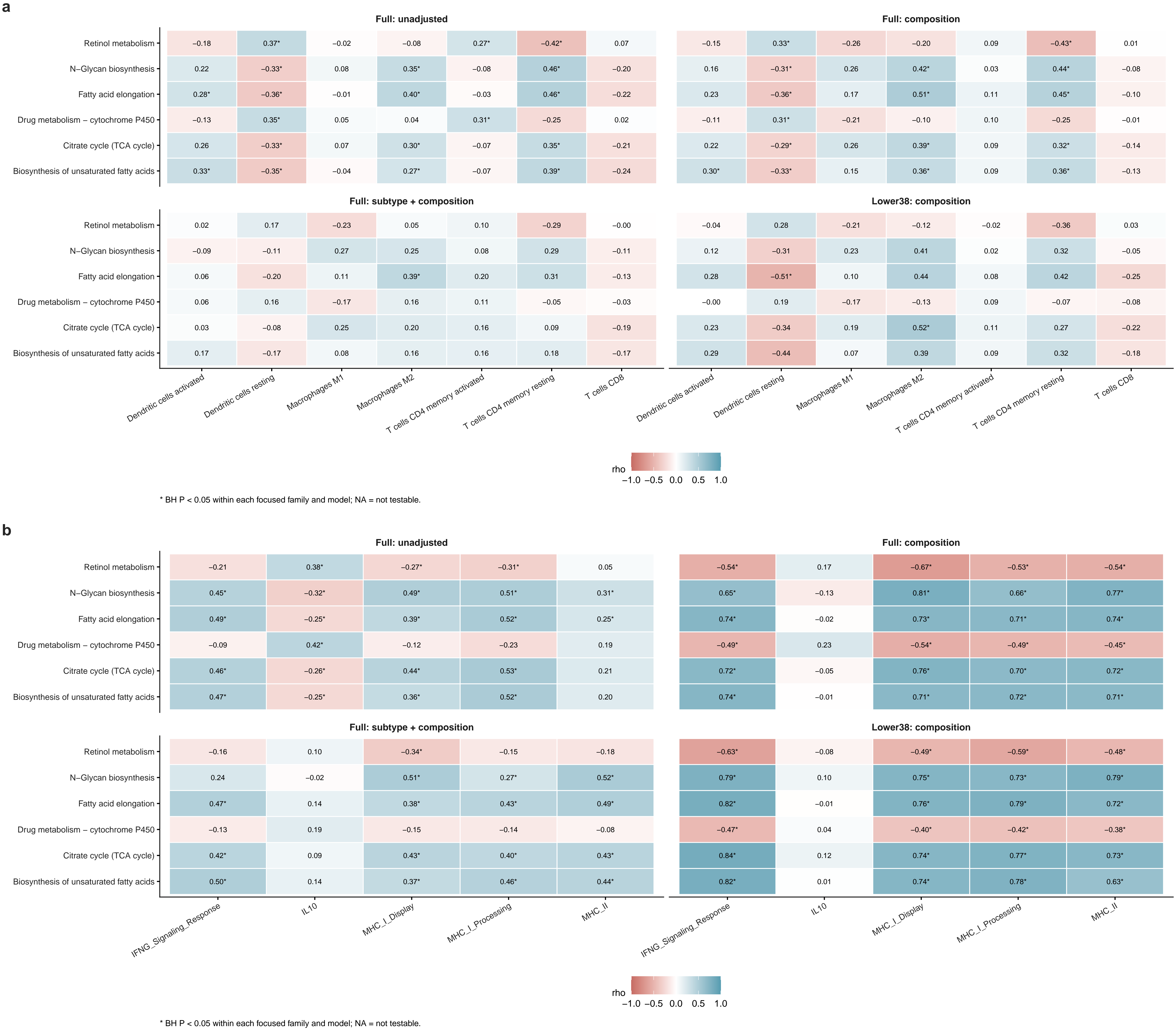

a
Full: unadjusted
Retinol metabolism −0.18 0.37* −0.02 −0.08 0.27* −0.42* 0.07
N−Glycan biosynthesis 0.22 −0.33* 0.08 0.35* −0.08 0.46* −0.20
Fatty acid elongation 0.28* −0.36* −0.01 0.40* −0.03 0.46* −0.22
Drug metabolism − cytochrome P450 −0.13 0.35* 0.05 0.04 0.31* −0.25 0.02
Citrate cycle (TCA cycle) 0.26 −0.33* 0.07 0.30* −0.07 0.35* −0.21
Biosynthesis of unsaturated fatty acids 0.33* −0.35* −0.04 0.27* −0.07 0.39* −0.24
Full: composition
−0.15 0.33* −0.26 −0.20 0.09 −0.43* 0.01
0.16 −0.31* 0.26 0.42* 0.03 0.44* −0.08
0.23 −0.36* 0.17 0.51* 0.11 0.45* −0.10
−0.11 0.31* −0.21 −0.10 0.10 −0.25 −0.01
0.22 −0.29* 0.26 0.39* 0.09 0.32* −0.14
0.30* −0.33* 0.15 0.36* 0.09 0.36* −0.13
Full: subtype + composition
Retinol metabolism 0.02 0.17 −0.23 0.05 0.10 −0.29 −0.00
N−Glycan biosynthesis −0.09 −0.11 0.27 0.25 0.08 0.29 −0.11
Fatty acid elongation 0.06 −0.20 0.11 0.39* 0.20 0.31 −0.13
Drug metabolism − cytochrome P450 0.06 0.16 −0.17 0.16 0.11 −0.05 −0.03
Citrate cycle (TCA cycle) 0.03 −0.08 0.25 0.20 0.16 0.09 −0.19
Biosynthesis of unsaturated fatty acids 0.17 −0.17 0.08 0.16 0.16 0.18 −0.17
Dendritic cells activated
Dendritic cells resting
Macrophages M1
Macrophages M2
T cells CD4 memory activated
T cells CD4 memory resting
T cells CD8
Lower38: composition
−0.04 0.28 −0.21 −0.12 −0.02 −0.36 0.03
0.12 −0.31 0.23 0.41 0.02 0.32 −0.05
0.28 −0.51* 0.10 0.44 0.08 0.42 −0.25
−0.00 0.19 −0.17 −0.13 0.09 −0.07 −0.08
0.23 −0.34 0.19 0.52* 0.11 0.27 −0.22
0.29 −0.44 0.07 0.39 0.09 0.32 −0.18
Dendritic cells activated
Dendritic cells resting
Macrophages M1
Macrophages M2
T cells CD4 memory activated
T cells CD4 memory resting
T cells CD8
rho
−1.0 −0.5 0.0 0.5 1.0
* BH P < 0.05 within each focused family and model; NA = not testable.
b
Full: unadjusted
Retinol metabolism −0.21 0.38* −0.27* −0.31* 0.05
N−Glycan biosynthesis 0.45* −0.32* 0.49* 0.51* 0.31*
Fatty acid elongation 0.49* −0.25* 0.39* 0.52* 0.25*
Drug metabolism − cytochrome P450 −0.09 0.42* −0.12 −0.23 0.19
Citrate cycle (TCA cycle) 0.46* −0.26* 0.44* 0.53* 0.21
Biosynthesis of unsaturated fatty acids 0.47* −0.25* 0.36* 0.52* 0.20
Full: composition
−0.54* 0.17 −0.67* −0.53* −0.54*
0.65* −0.13 0.81* 0.66* 0.77*
0.74* −0.02 0.73* 0.71* 0.74*
−0.49* 0.23 −0.54* −0.49* −0.45*
0.72* −0.05 0.76* 0.70* 0.72*
0.74* −0.01 0.71* 0.72* 0.71*
Full: subtype + composition
Retinol metabolism −0.16 0.10 −0.34* −0.15 −0.18
N−Glycan biosynthesis 0.24 −0.02 0.51* 0.27* 0.52*
Fatty acid elongation 0.47* 0.14 0.38* 0.43* 0.49*
Drug metabolism − cytochrome P450 −0.13 0.19 −0.15 −0.14 −0.08
Citrate cycle (TCA cycle) 0.42* 0.09 0.43* 0.40* 0.43*
Biosynthesis of unsaturated fatty acids 0.50* 0.14 0.37* 0.46* 0.44*
IFNG_Signaling_Response
IL10
MHC_I_Display
MHC_I_Processing
MHC_II
Lower38: composition
−0.63* −0.08 −0.49* −0.59* −0.48*
0.79* 0.10 0.75* 0.73* 0.79*
0.82* −0.01 0.76* 0.79* 0.72*
−0.47* 0.04 −0.40* −0.42* −0.38*
0.84* 0.12 0.74* 0.77* 0.73*
0.82* 0.01 0.74* 0.78* 0.63*
IFNG_Signaling_Response
IL10
MHC_I_Display
MHC_I_Processing
MHC_II
rho
−1.0 −0.5 0.0 0.5 1.0
* BH P < 0.05 within each focused family and model; NA = not testable.

### Figure6S.pdf

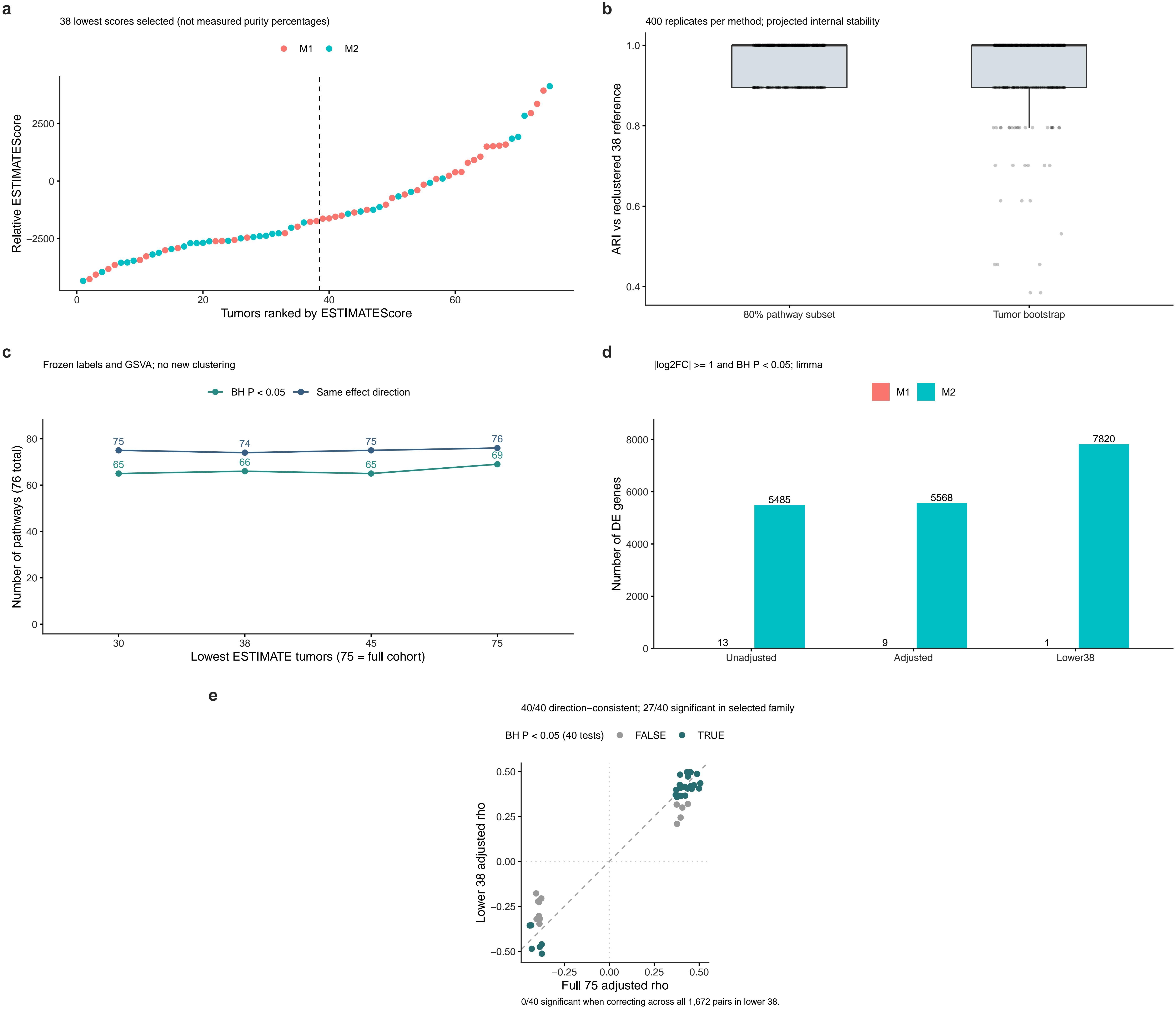

a
38 lowest scores selected (not measured purity percentages)
M1
M2
Relative ESTIMATEScore
2500
0
−2500
0
20
40
60
Tumors ranked by ESTIMATEScore
b
400 replicates per method; projected internal stability
ARI vs reclustered 38 reference
1.0
0.8
0.6
0.4
80% pathway subset
Tumor bootstrap
c
Frozen labels and GSVA; no new clustering
BH P < 0.05
Same effect direction
Number of pathways (76 total)
80
60
40
20
0
75
74
75
76
65
66
65
69
30
38
45
75
Lowest ESTIMATE tumors (75 = full cohort)
d
|log2FC| >= 1 and BH P < 0.05; limma
M1
M2
Number of DE genes
8000
6000
4000
2000
0
13
5485
9
5568
1
7820
Unadjusted
Adjusted
Lower38
e
40/40 direction−consistent; 27/40 significant in selected family
BH P < 0.05 (40 tests)
FALSE
TRUE
Lower 38 adjusted rho
0.50
0.25
0.00
−0.25
−0.50
−0.25
0.00
0.25
0.50
Full 75 adjusted rho
0/40 significant when correcting across all 1,672 pairs in lower 38.

### Figure7S1.pdf

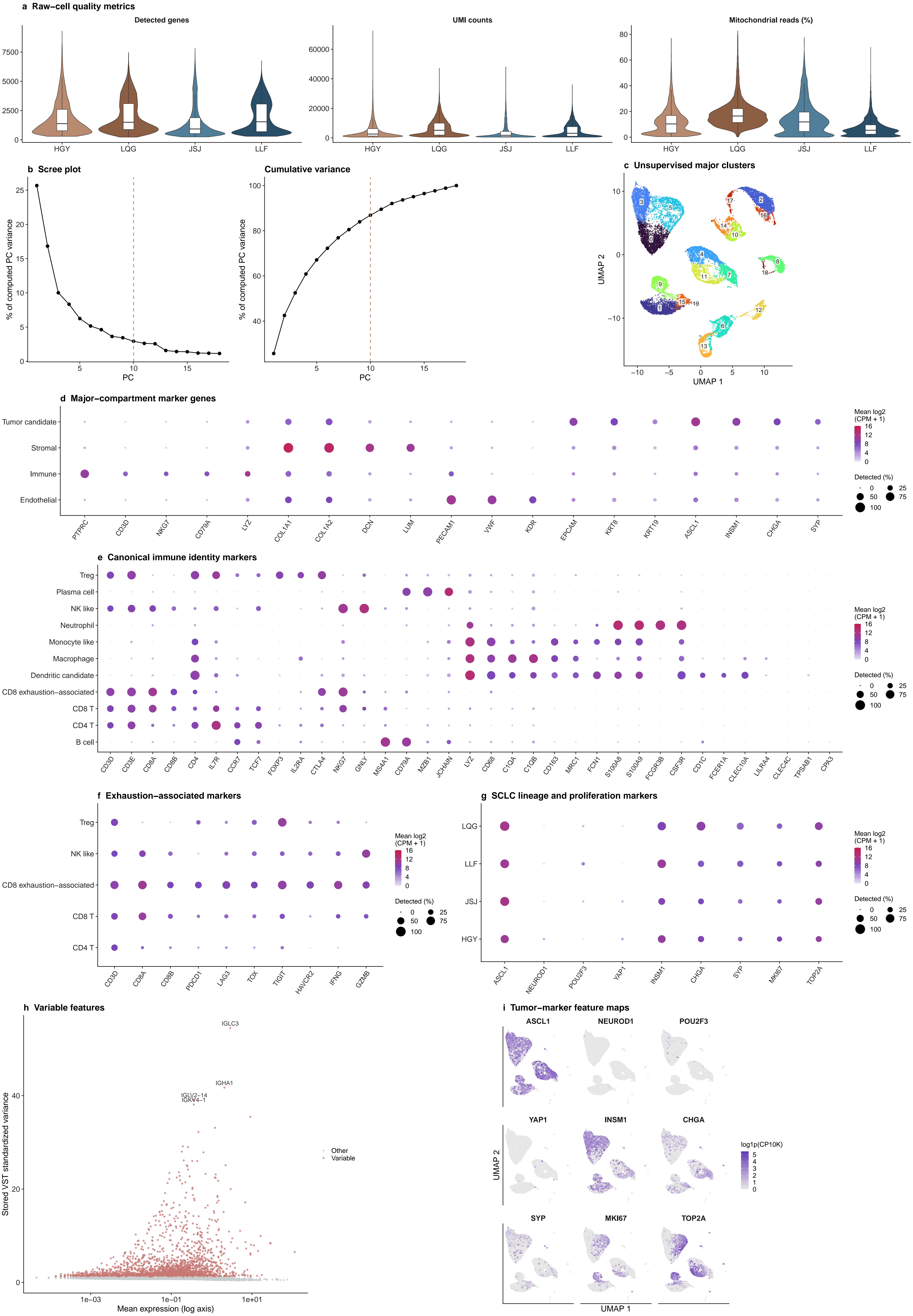

a Raw−cell quality metrics
Detected genes
7500
5000
2500
0
HGY
LQG
JSJ
LLF
UMI counts
60000
40000
20000
0
HGY
LQG
JSJ
LLF
Mitochondrial reads (%)
80
60
40
20
0
HGY
LQG
JSJ
LLF
b Scree plot
% of computed PC variance
25
20
15
10
5
0
5
10
15
PC
Cumulative variance
% of computed PC variance
100
80
60
40
5
10
15
PC
c Unsupervised major clusters
UMAP 2
10
0
−10
3
5
0
17
2
16
14
10
4
11
7
8
18
9
1
15
19
12
6
13
−10
−5
0
5
10
UMAP 1
d Major−compartment marker genes
Tumor candidate
Stromal
Immune
Endothelial
PTPRC
CD3D
NKG7
CD79A
LYZ
COL1A1
COL1A2
DCN
LUM
PECAM1
VWF
KDR
EPCAM
KRT8
KRT19
ASCL1
INSM1
CHGA
SYP
Mean log2 (CPM + 1)
16
12
8
4
0
Detected (%)
0
25
50
75
100
e Canonical immune identity markers
Treg
Plasma cell
NK like
Neutrophil
Monocyte like
Macrophage
Dendritic candidate
CD8 exhaustion−associated
CD8 T
CD4 T
B cell
CD3D
CD3E
CD8A
CD8B
CD4
IL7R
CCR7
TCF7
FOXP3
IL2RA
CTLA4
NKG7
GNLY
MS4A1
CD79A
MZB1
JCHAIN
LYZ
CD68
C1QA
C1QB
CD163
MRC1
FCN1
S100A8
S100A9
FCGR3B
CSF3R
CD1C
FCER1A
CLEC10A
LILRA4
CLEC4C
TPSAB1
CPA3
Mean log2 (CPM + 1)
16
12
8
4
0
Detected (%)
0
25
50
75
100
f Exhaustion−associated markers
Treg
NK like
CD8 exhaustion−associated
CD8 T
CD4 T
CD3D
CD8A
CD8B
PDCD1
LAG3
TOX
TIGIT
HAVCR2
IFNG
GZMB
Mean log2 (CPM + 1)
16
12
8
4
0
Detected (%)
0
25
50
75
100
g SCLC lineage and proliferation markers
LQG
LLF
JSJ
HGY
ASCL1
NEUROD1
POU2F3
YAP1
INSM1
CHGA
SYP
MKI67
TOP2A
Mean log2 (CPM + 1)
16
12
8
4
0
Detected (%)
0
25
50
75
100
h Variable features
Stored VST standardized variance
40
20
0
IGLC3
IGHA1
IGLV2−14
IGKV4−1
1e−03
1e−01
1e+01
Mean expression (log axis)
Other
Variable
i Tumor−marker feature maps
ASCL1
NEUROD1
POU2F3
YAP1
INSM1
CHGA
SYP
MKI67
TOP2A
UMAP 2
UMAP 1
log1p(CP10K)
5
4
3
2
1
0

### Figure7S2.pdf

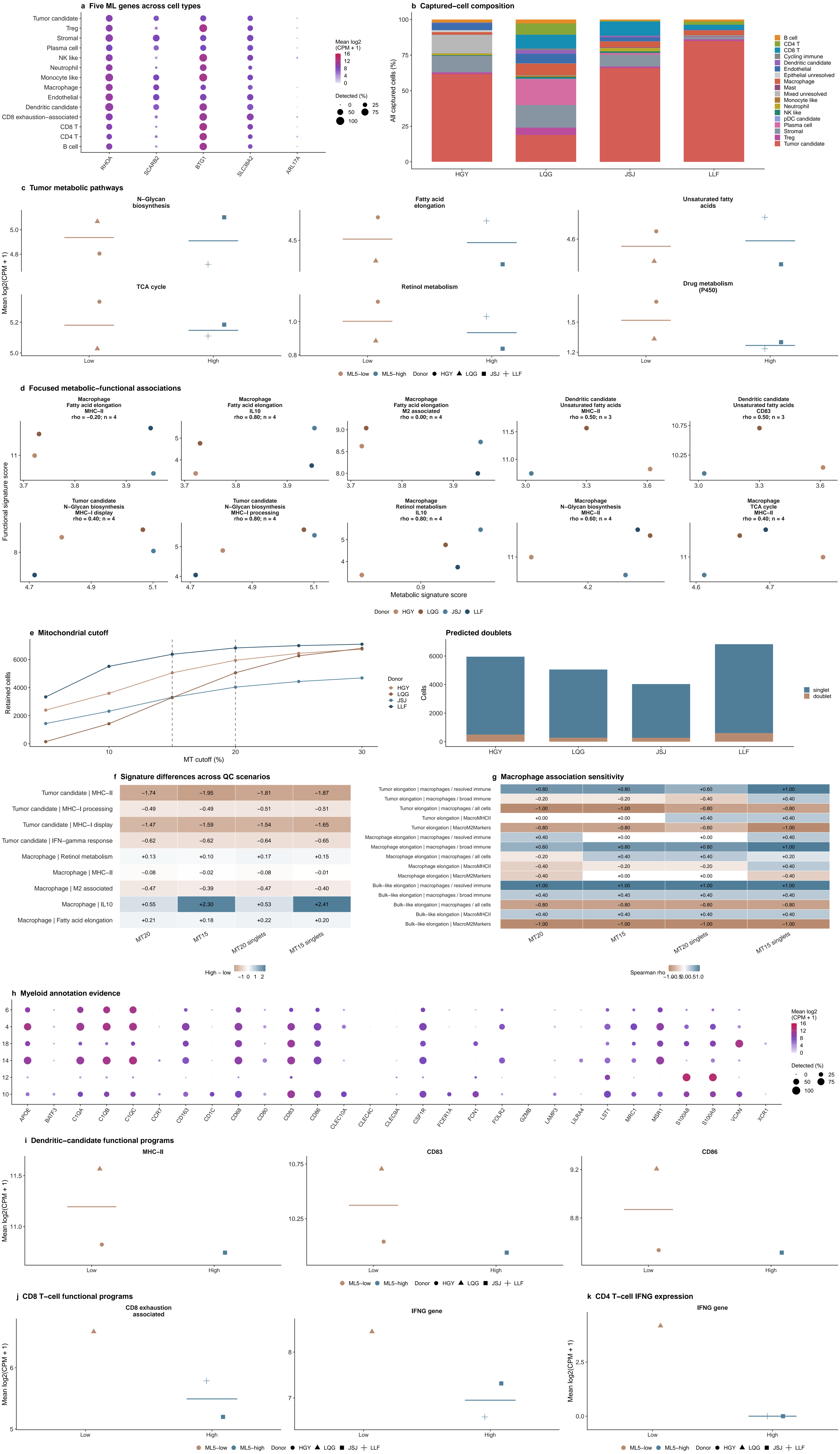

a Five ML genes across cell types
Tumor candidate
Treg
Stromal
Plasma cell
NK like
Neutrophil
Monocyte like
Macrophage
Endothelial
Dendritic candidate
CD8 exhaustion−associated
CD8 T
CD4 T
B cell
RHOA
SCARB2
BTG1
SLC38A2
ARL17A
Mean log2 (CPM + 1)
16
12
8
4
0
Detected (%)
0
25
50
75
100

b Captured−cell composition
All captured cells (%)
100
75
50
25
0
HGY
LQG
JSJ
LLF
B cell
CD4 T
CD8 T
Cycling immune
Dendritic candidate
Endothelial
Epithelial unresolved
Macrophage
Mast
Mixed unresolved
Monocyte like
Neutrophil
NK like
pDC candidate
Plasma cell
Stromal
Treg
Tumor candidate

c Tumor metabolic pathways
Mean log2(CPM + 1)
N−Glycan biosynthesis
5.0
4.8
Fatty acid elongation
4.5
Unsaturated fatty acids
4.6
TCA cycle
5.2
5.0
Low
High
Retinol metabolism
1.0
0.8
Low
High
Drug metabolism (P450)
1.5
1.2
Low
High
ML5−low
ML5−high
Donor
HGY
LQG
JSJ
LLF

d Focused metabolic−functional associations
Functional signature score
Macrophage Fatty acid elongation MHC−II rho = −0.20; n = 4
11
3.7 3.8 3.9
Macrophage Fatty acid elongation IL10 rho = 0.80; n = 4
5
4
3.7 3.8 3.9
Macrophage Fatty acid elongation M2 associated rho = 0.00; n = 4
9.0
8.5
8.0
3.7 3.8 3.9
Dendritic candidate Unsaturated fatty acids MHC−II rho = 0.50; n = 3
11.5
11.0
3.0 3.3 3.6
Dendritic candidate Unsaturated fatty acids CD83 rho = 0.50; n = 3
10.75
10.25
3.0 3.3 3.6
Tumor candidate N−Glycan biosynthesis MHC−I display rho = 0.40; n = 4
8
4.7 4.9 5.1
Tumor candidate N−Glycan biosynthesis MHC−I processing rho = 0.80; n = 4
5
4
4.7 4.9 5.1
Macrophage Retinol metabolism IL10 rho = 0.80; n = 4
5
4
0.9
Macrophage N−Glycan biosynthesis MHC−II rho = 0.60; n = 4
11
4.2
Macrophage TCA cycle MHC−II rho = 0.40; n = 4
11
4.6 4.7
Metabolic signature score
Donor
HGY
LQG
JSJ
LLF

e Mitochondrial cutoff
Retained cells
6000
4000
2000
0
10 20 30
MT cutoff (%)
Donor
HGY
LQG
JSJ
LLF

Predicted doublets
Cells
6000
4000
2000
0
HGY
LQG
JSJ
LLF
singlet
doublet

f Signature differences across QC scenarios
Tumor candidate | MHC−II −1.74 −1.95 −1.81 −1.87
Tumor candidate | MHC−I processing −0.49 −0.49 −0.51 −0.51
Tumor candidate | MHC−I display −1.47 −1.59 −1.54 −1.65
Tumor candidate | IFN−gamma response −0.62 −0.62 −0.64 −0.65
Macrophage | Retinol metabolism +0.13 +0.10 +0.17 +0.15
Macrophage | MHC−II −0.08 −0.02 −0.08 −0.01
Macrophage | M2 associated −0.47 −0.39 −0.47 −0.40
Macrophage | IL10 +0.55 +2.30 +0.53 +2.41
Macrophage | Fatty acid elongation +0.21 +0.18 +0.22 +0.20
MT20
MT15
MT20 singlets
MT15 singlets
High − low
−1 0 1 2

g Macrophage association sensitivity
Tumor elongation | macrophages / resolved immune +0.80 +0.80 +0.60 +1.00
Tumor elongation | macrophages / broad immune −0.20 −0.20 −0.40 +0.40
Tumor elongation | macrophages / all cells −1.00 −1.00 −0.80 −0.80
Tumor elongation | MacroMHCII +0.00 +0.00 +0.40 +0.40
Tumor elongation | MacroM2Markers −0.80 −0.80 −0.60 −1.00
Macrophage elongation | macrophages / resolved immune +0.40 +0.00 +0.00 +0.40
Macrophage elongation | macrophages / broad immune +0.60 +0.80 +0.80 +1.00
Macrophage elongation | macrophages / all cells −0.20 +0.40 +0.40 +0.20
Macrophage elongation | MacroMHCII −0.40 −0.20 −0.20 +0.40
Macrophage elongation | MacroM2Markers −0.40 +0.00 +0.00 −0.40
Bulk−like elongation | macrophages / resolved immune +1.00 +1.00 +1.00 +1.00
Bulk−like elongation | macrophages / broad immune +0.40 +0.40 +0.40 +0.40
Bulk−like elongation | macrophages / all cells −0.80 −0.80 −0.80 −0.80
Bulk−like elongation | MacroMHCII +0.40 +0.40 +0.40 +0.40
Bulk−like elongation | MacroM2Markers −1.00 −1.00 −1.00 −1.00
MT20
MT15
MT20 singlets
MT15 singlets
Spearman rho
−1.0 −0.5 0.0 0.5 1.0

h Myeloid annotation evidence
6
4
18
14
12
10
APOE
BATF3
C1QA
C1QB
C1QC
CCR7
CD163
CD1C
CD68
CD80
CD83
CD86
CLEC10A
CLEC4C
CLEC9A
CSF1R
FCER1A
FCN1
FOLR2
GZMB
LAMP3
LILRA4
LST1
MRC1
MSR1
S100A8
S100A9
VCAN
XCR1
Mean log2 (CPM + 1)
16
12
8
4
0
Detected (%)
0
25
50
75
100

i Dendritic−candidate functional programs
Mean log2(CPM + 1)
MHC−II
11.5
11.0
Low
High
CD83
10.75
10.25
Low
High
CD86
9.2
8.8
Low
High
ML5−low
ML5−high
Donor
HGY
LQG
JSJ
LLF

j CD8 T−cell functional programs
Mean log2(CPM + 1)
CD8 exhaustion associated
6
5
Low
High
IFNG gene
8
7
Low
High
ML5−low
ML5−high
Donor
HGY
LQG
JSJ
LLF

k CD4 T−cell IFNG expression
Mean log2(CPM + 1)
IFNG gene
2.5
0.0
Low
High
ML5−low
ML5−high
Donor
HGY
LQG
JSJ
LLF

### Figure7S3.pdf

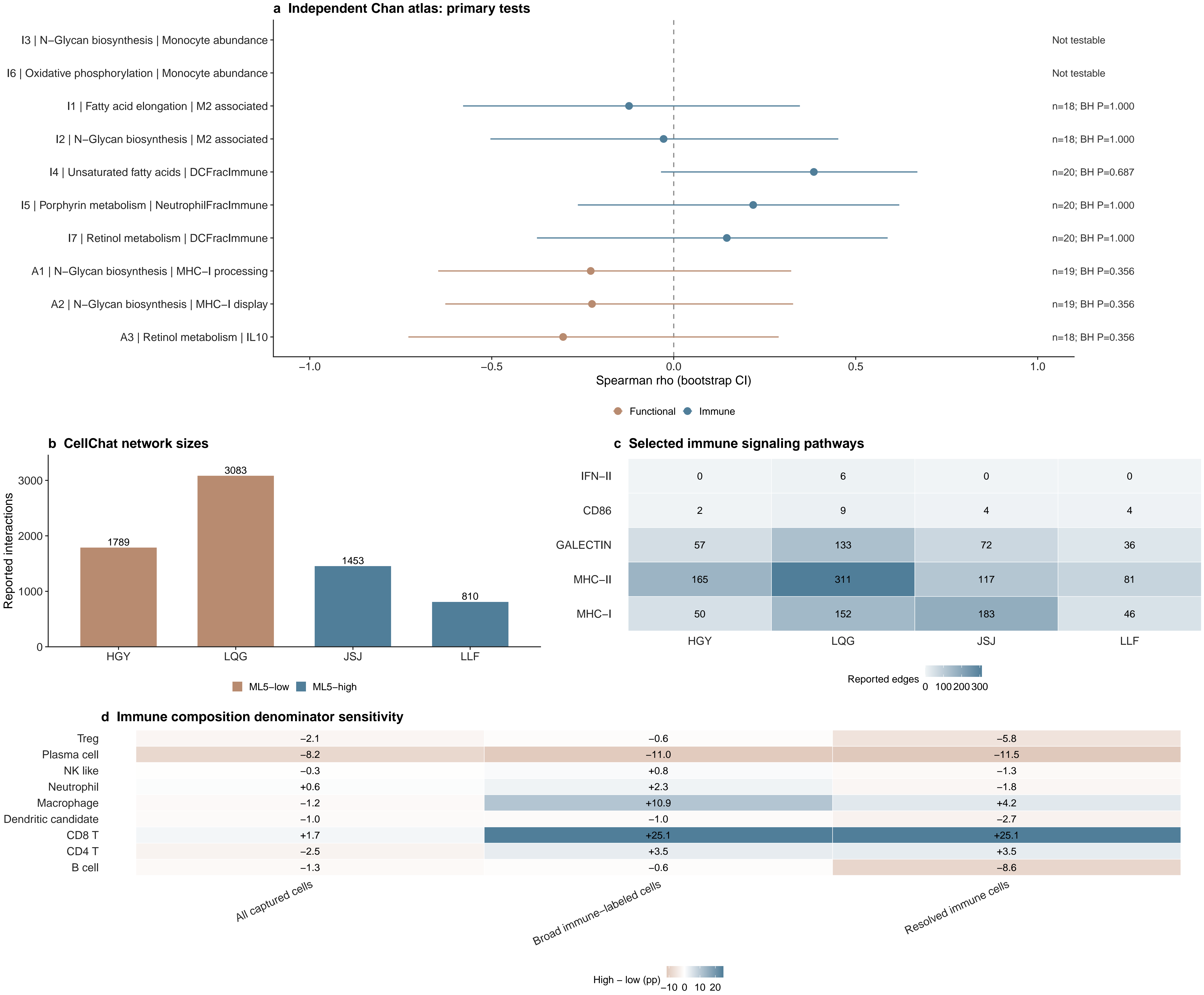

a Independent Chan atlas: primary tests
I3 | N–Glycan biosynthesis | Monocyte abundance Not testable
I6 | Oxidative phosphorylation | Monocyte abundance Not testable
I1 | Fatty acid elongation | M2 associated n=18; BH P=1.000
I2 | N–Glycan biosynthesis | M2 associated n=18; BH P=1.000
I4 | Unsaturated fatty acids | DCFracImmune n=20; BH P=0.687
I5 | Porphyrin metabolism | NeutrophilFracImmune n=20; BH P=1.000
I7 | Retinol metabolism | DCFracImmune n=20; BH P=1.000
A1 | N–Glycan biosynthesis | MHC–I processing n=19; BH P=0.356
A2 | N–Glycan biosynthesis | MHC–I display n=19; BH P=0.356
A3 | Retinol metabolism | IL10 n=18; BH P=0.356
–1.0 –0.5 0.0 0.5 1.0
Spearman rho (bootstrap CI)
Functional
Immune
b CellChat network sizes
Reported interactions
0 1000 2000 3000
1789 3083 1453 810
HGY LQG JSJ LLF
ML5–low
ML5–high
c Selected immune signaling pathways
IFN–II 0 6 0 0
CD86 2 9 4 4
GALECTIN 57 133 72 36
MHC–II 165 311 117 81
MHC–I 50 152 183 46
HGY LQG JSJ LLF
Reported edges
0 100 200 300
d Immune composition denominator sensitivity
Treg –2.1 –0.6 –5.8
Plasma cell –8.2 –11.0 –11.5
NK like –0.3 +0.8 –1.3
Neutrophil +0.6 +2.3 –1.8
Macrophage –1.2 +10.9 +4.2
Dendritic candidate –1.0 –1.0 –2.7
CD8 T +1.7 +25.1 +25.1
CD4 T –2.5 +3.5 +3.5
B cell –1.3 –0.6 –8.6
All captured cells
Broad immune–labeled cells
Resolved immune cells
High – low (pp)
–10 0 10 20

### Figure8S1.pdf

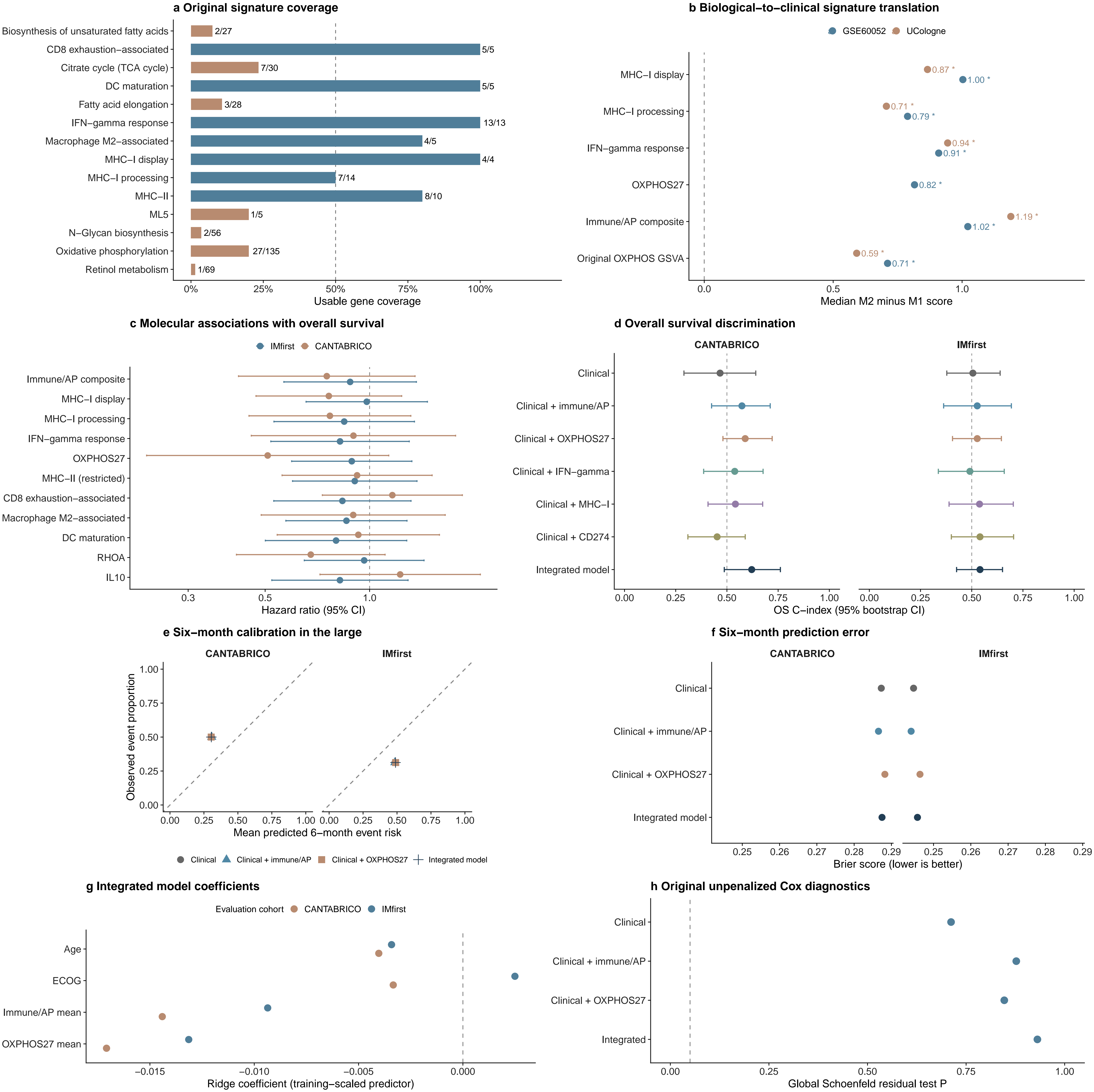

a Original signature coverage
Biosynthesis of unsaturated fatty acids 2/27
CD8 exhaustion–associated 5/5
Citrate cycle (TCA cycle) 7/30
DC maturation 5/5
Fatty acid elongation 3/28
IFN–gamma response 13/13
Macrophage M2–associated 4/5
MHC–I display 4/4
MHC–I processing 7/14
MHC–II 8/10
ML5 1/5
N–Glycan biosynthesis 2/56
Oxidative phosphorylation 27/135
Retinol metabolism 1/69
0% 25% 50% 75% 100%
Usable gene coverage

b Biological–to–clinical signature translation
GSE60052
UCologne
MHC–I display 0.87 * 1.00 *
MHC–I processing 0.71 * 0.79 *
IFN–gamma response 0.94 * 0.91 *
OXPHOS27 0.82 *
Immune/AP composite 1.19 * 1.02 *
Original OXPHOS GSVA 0.59 * 0.71 *
0.0 0.5 1.0
Median M2 minus M1 score

c Molecular associations with overall survival
IMfirst
CANTABRICO
Immune/AP composite
MHC–I display
MHC–I processing
IFN–gamma response
OXPHOS27
MHC–II (restricted)
CD8 exhaustion–associated
Macrophage M2–associated
DC maturation
RHOA
IL10
0.3 0.5 1.0
Hazard ratio (95% CI)

d Overall survival discrimination
CANTABRICO
IMfirst
Clinical
Clinical + immune/AP
Clinical + OXPHOS27
Clinical + IFN–gamma
Clinical + MHC–I
Clinical + CD274
Integrated model
0.00 0.25 0.50 0.75 1.00
0.00 0.25 0.50 0.75 1.00
OS C–index (95% bootstrap CI)

e Six–month calibration in the large
CANTABRICO
IMfirst
Observed event proportion
1.00
0.75
0.50
0.25
0.00
0.00 0.25 0.50 0.75 1.00
0.00 0.25 0.50 0.75 1.00
Mean predicted 6–month event risk
Clinical
Clinical + immune/AP
Clinical + OXPHOS27
Integrated model

f Six–month prediction error
CANTABRICO
IMfirst
Clinical
Clinical + immune/AP
Clinical + OXPHOS27
Integrated model
0.25 0.26 0.27 0.28 0.29
0.25 0.26 0.27 0.28 0.29
Brier score (lower is better)

g Integrated model coefficients
Evaluation cohort
CANTABRICO
IMfirst
Age
ECOG
Immune/AP mean
OXPHOS27 mean
–0.015 –0.010 –0.005 0.000
Ridge coefficient (training–scaled predictor)

h Original unpenalized Cox diagnostics
Clinical
Clinical + immune/AP
Clinical + OXPHOS27
Integrated
0.00 0.25 0.50 0.75 1.00
Global Schoenfeld residual test P

### Figure8S2.pdf

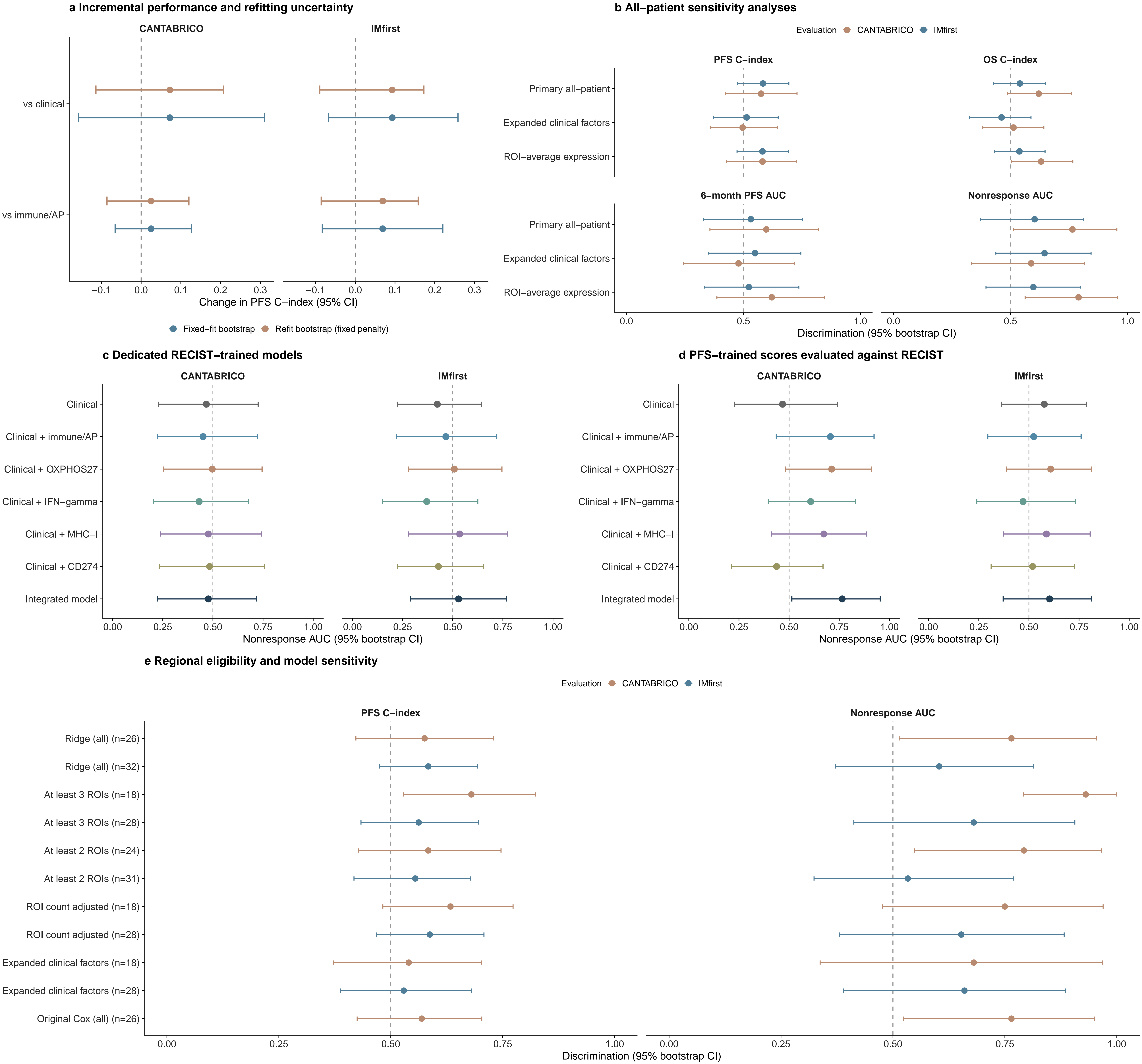

a Incremental performance and refitting uncertainty
CANTABRICO
IMfirst
vs clinical
vs immune/AP
−0.1 0.0 0.1 0.2 0.3
−0.1 0.0 0.1 0.2 0.3
Change in PFS C−index (95% CI)
Fixed−fit bootstrap
Refit bootstrap (fixed penalty)
b All−patient sensitivity analyses
Evaluation
CANTABRICO
IMfirst
PFS C−index
OS C−index
Primary all−patient
Expanded clinical factors
ROI−average expression
6−month PFS AUC
Nonresponse AUC
Primary all−patient
Expanded clinical factors
ROI−average expression
0.0 0.5 1.0
0.0 0.5 1.0
Discrimination (95% bootstrap CI)
c Dedicated RECIST−trained models
CANTABRICO
IMfirst
Clinical
Clinical + immune/AP
Clinical + OXPHOS27
Clinical + IFN−gamma
Clinical + MHC−I
Clinical + CD274
Integrated model
0.00 0.25 0.50 0.75 1.00
0.00 0.25 0.50 0.75 1.00
Nonresponse AUC (95% bootstrap CI)
d PFS−trained scores evaluated against RECIST
CANTABRICO
IMfirst
Clinical
Clinical + immune/AP
Clinical + OXPHOS27
Clinical + IFN−gamma
Clinical + MHC−I
Clinical + CD274
Integrated model
0.00 0.25 0.50 0.75 1.00
0.00 0.25 0.50 0.75 1.00
Nonresponse AUC (95% bootstrap CI)
e Regional eligibility and model sensitivity
Evaluation
CANTABRICO
IMfirst
PFS C−index
Nonresponse AUC
Ridge (all) (n=26)
Ridge (all) (n=32)
At least 3 ROIs (n=18)
At least 3 ROIs (n=28)
At least 2 ROIs (n=24)
At least 2 ROIs (n=31)
ROI count adjusted (n=18)
ROI count adjusted (n=28)
Expanded clinical factors (n=18)
Expanded clinical factors (n=28)
Original Cox (all) (n=26)
0.00 0.25 0.50 0.75 1.00
0.00 0.25 0.50 0.75 1.00
Discrimination (95% bootstrap CI)

### Figure8S3.pdf

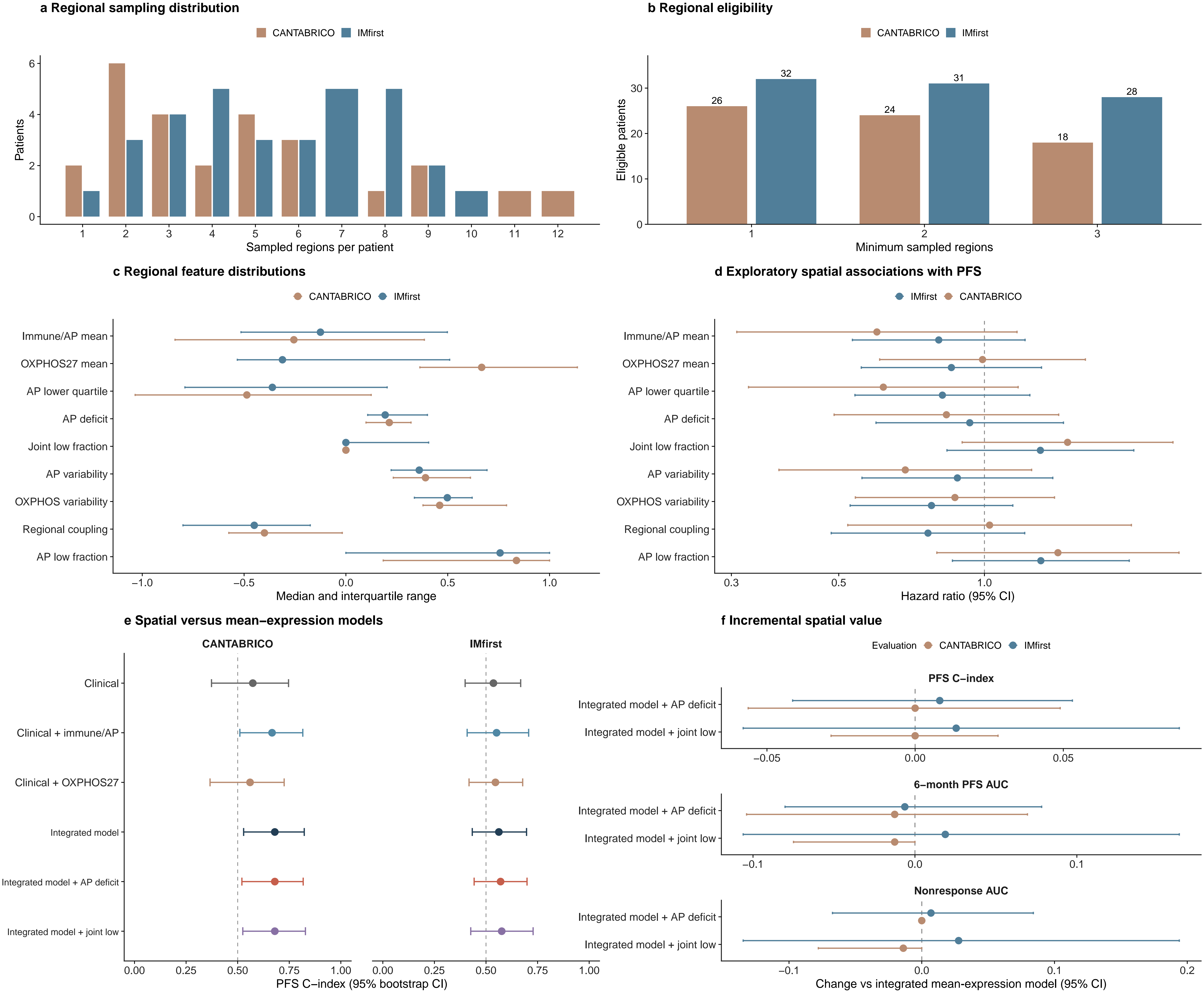

a Regional sampling distribution
CANTABRICO
IMfirst
Patients
0
2
4
6
1 2 3 4 5 6 7 8 9 10 11 12
Sampled regions per patient

b Regional eligibility
CANTABRICO
IMfirst
Eligible patients
0
10
20
30
26
32
24
31
18
28
1 2 3
Minimum sampled regions

c Regional feature distributions
CANTABRICO
IMfirst
Immune/AP mean
OXPHOS27 mean
AP lower quartile
AP deficit
Joint low fraction
AP variability
OXPHOS variability
Regional coupling
AP low fraction
−1.0 −0.5 0.0 0.5 1.0
Median and interquartile range

d Exploratory spatial associations with PFS
IMfirst
CANTABRICO
Immune/AP mean
OXPHOS27 mean
AP lower quartile
AP deficit
Joint low fraction
AP variability
OXPHOS variability
Regional coupling
AP low fraction
0.3 0.5 1.0
Hazard ratio (95% CI)

e Spatial versus mean−expression models
CANTABRICO
IMfirst
Clinical
Clinical + immune/AP
Clinical + OXPHOS27
Integrated model
Integrated model + AP deficit
Integrated model + joint low
0.00 0.25 0.50 0.75 1.00
0.00 0.25 0.50 0.75 1.00
PFS C−index (95% bootstrap CI)

f Incremental spatial value
Evaluation
CANTABRICO
IMfirst
PFS C−index
Integrated model + AP deficit
Integrated model + joint low
−0.05 0.00 0.05
6−month PFS AUC
Integrated model + AP deficit
Integrated model + joint low
−0.1 0.0 0.1
Nonresponse AUC
Integrated model + AP deficit
Integrated model + joint low
−0.1 0.0 0.1 0.2
Change vs integrated mean-expression model (95% CI)
